# Loss of VWA8 leads to increased brown fat activity

**DOI:** 10.64898/2026.12.24.776663

**Authors:** Nicolás Gómez-Banoy, Luiza Rachel Pinheiro de Carvalho, Kaja Plucińska, Renan Aparicio, Ksenia Morozova, Avi Adler, Meltem E. Kars, Amrit Hingorani, Tyler K. Heiss, Jorge A. Barrero, Nakul Karandikar, Ruijie Xiang, Giulia Pagano, Katherine Lawler, Mohammed Faiz Hussain, Anurag Sharma, H. Amalia Pasolli, Lawrence Kazak, Tarun M. Kapoor, Heiko Schöder, I. Sadaf Farooqi, Rajat M Gupta, Yuval Itan, Richard P. Lifton, Paul Cohen

**Affiliations:** Weslie R. and William H. Janeway Laboratory of Molecular Metabolism, The Rockefeller University; New York, 10065, USA; Division of Endocrinology, Diabetes and Metabolism, Department of Medicine, Weill Cornell Medicine; New York, 10065, USA; Division of Endocrinology, Department of Medicine, Memorial Sloan Kettering Cancer Center; New York, 10065, USA; Laboratory of Human Genetics and Genomics, The Rockefeller University; New York, 10065, USA; The Charles Bronfman Institute for Personalized Medicine, Icahn School of Medicine at Mount Sinai; New York, 10029, USA; The Windreich Department of Artificial Intelligence and Human Health, Icahn School of Medicine at Mount Sinai; New York, 10029, USA; Laboratory of Chemistry and Cell Biology, The Rockefeller University; New York, 10065, USA; Weill Cornell/Rockefeller/Sloan Kettering Tri-Institutional MD-PhD Program; New York, 10065, USA; Institute of Metabolic Science, Metabolic Research Laboratories and NIHR Cambridge Biomedical Research Centre, Addenbrooke’s Hospital; Cambridge, CB2 0QQ, UK; Rosalind & Morris Goodman Cancer Institute, McGill University; Montreal, H3A1A3, Canada; Department of Biochemistry, McGill University; Montreal, H3G 1Y6, Canada; Electron Microscopy Resource Center, The Rockefeller University; New York, 10065, USA; Molecular Imaging and Therapy Service, Department of Radiology, Memorial Sloan Kettering Cancer Center; New York, 10065, USA; Divisions of Genetics and Cardiovascular Medicine, Brigham and Women’s Hospital, Harvard Medical School; Boston, 02115, USA; Cardiovascular Disease Initiative, The Broad Institute of Harvard and MIT; Cambridge, 02142, USA; Department of Genetics and Genomics Sciences, Icahn School of Medicine at Mount Sinai; New York, 10029, USA; Mindich Child Health and Development Institute, Icahn School of Medicine at Mount Sinai; New York, 10029, USA

## Abstract

Brown adipose tissue (BAT) metabolic activity has been strongly associated with protection from cardiometabolic diseases, however a causal role in adult human health has not been established. Here, we screened individuals with extreme brown fat phenotypes for predicted functionally deleterious variants to discover genetic determinants of BAT activity. We identified a protein truncating variant (PTV) in Von Willebrand factor A domain-containing protein 8 (VWA8) in a person with BAT after age 65. Mice with loss of Vwa8 demonstrate increased BAT thermogenesis and improved cold tolerance. Mechanistically, Vwa8 loss of function promotes thermogenic gene expression and uncoupled respiration in brown adipocytes, while overexpression of the long isoform of Vwa8 suppresses these processes. Together, our findings confirm a rare human genetic variant which affects BAT function.

## Main Text

Obesity is a complex metabolic disorder characterized by elevated BMI and accumulation of adipose tissue that adversely affects health (*1*). Obesity is a major risk factor for type 2 diabetes, hypertension, and cardiovascular disease, and excess adiposity is independently associated with an increase in mortality across all age groups (*2*). Dysfunctional adipose tissue is a hallmark of the obese state and may contribute to the pathophysiology of these complications (*3*). White adipose tissue (WAT), mostly located in subcutaneous and visceral depots, stores energy in the form of triglycerides. On the other hand, brown adipose tissue (BAT) dissipates energy as heat via uncoupled respiration and other futile cycles, and its metabolic activity in adult humans is associated with decreased prevalence of cardiometabolic diseases (*4, 5*).

Since the reports of functional BAT in adult humans in 2009 (*6–9*), several clinical studies have demonstrated that activation of this tissue through cold exposure or beta-adrenergic agonism can improve glucose homeostasis (*10–13*). Our group characterized a large cohort of individuals (∼50,000) based on the presence of BAT in clinical 18F-fluorodeoxyglucose positron emission tomography–computed tomography (^18^F-FDG PET/CT) scans and showed that BAT presence is linked to lower risk of cardiometabolic disorders (*5*). More recently, in an expanded cohort of over 100,000 patients, we demonstrated that higher overall BAT metabolic activity and increased activity in specific BAT depots, like the supraclavicular and the axillary, are associated with an improved cardiovascular metabolic profile (*14*). In both of our studies, we observed an inverse correlation between BAT metabolic activity and age. Consistent with this, human studies analyzing FDG PET/CT scans after cold exposure in healthy volunteers aged 20-73 revealed that BAT activation is markedly reduced after age 60 (*15*).

Gain and loss of function (LOF) studies have identified genetic regulators of BAT in mouse models and a causal relationship between the activity of thermogenic adipocytes and whole-body metabolism (*16–19*). Moreover, a study in diversity outbred mice confirmed strong genetic regulation of the BAT proteome that correlated with susceptibility to metabolic diseases (*20*). In humans, a variant in the obesity-associated locus *FTO* was shown to regulate thermogenic adipocyte development (*21*). Studies of healthy subjects in the Netherlands demonstrated significant differences in BAT volume between individuals with European and South Asian ancestry, despite living in the same geographical region (*22*). Moreover, studies in East Asian populations have linked common variants in *UCP1* and *ADRB3* to age-related changes in BAT volume (*23*), and one common polymorphism in *ADRB2* has been associated with BAT activity in 18F-FDG PET/CT scans (*24*). However, these variants have not been shown to causally affect brown fat function or whole-body physiology.

Here, we leveraged our large human cohort to identify rare, high-impact germline variants associated with enhanced brown fat function in humans. We demonstrate that a protein-truncating variant in VWA8 leads to LOF and results in higher BAT activity by upregulating thermogenic gene expression and uncoupled respiration.

## Results

### Predicted protein-truncating variants among people with extreme BAT phenotypes

Among patients from our Expanded BAT Cohort with available FDG-PET/CT scans (N=101,243 patients), N=8,897 people were BAT+ of whom most (N=8,709) had a BAT metabolic activity measurement (*14*). We identified patients with extreme BAT phenotypes, defined by (a) high BAT metabolic activity assessed with our validated machine learning method (*25*) (≥ 90^th^ percentile BAT metabolic activity: N=871/8,709 patients with BAT metabolic activity measurements, 0.86% of total 101,243 patient cohort), and/or (b) age-retained BAT (BAT presence ≥ 65 years of age: N=1,876/8,897 patients with BAT presence, 1.8% of total 101,243 patient cohort). After screening these patients for available whole exome sequencing (WES), we identified N=25 people with high-activity BAT and N=34 with age-retained BAT (with no overlapping cases), in whom we searched for predicted protein-truncating variants given the small number of cases.

To prioritize variants for functional investigation in BAT, we filtered to a panel of genes expressed in human and/or mouse BAT (fig. S1a, table S1) compiled from literature curation, the BATLAS (human and mouse BAT transcriptomes) (*26*), genes enriched in mouse BAT compared to all other tissues in the BioGPS dataset (*27, 28*), and genes enriched in BAT compared to visceral white adipose tissue (VAT) based on RNA sequencing (*29*) or microarray data (*30*). We also reanalyzed publicly available transcriptomic data from paired human brown and white adipose tissue (*31*) to identify human BAT-enriched genes. We identified 5 genes with a PTV (N=5 variants, each in N=1 patient; Fig. 1A and table S2) among this gene panel, of which 4 genes *(ECH1, GIMAP2, HADHA, VWA8*) encode proteins that localize to mitochondria, peroxisomes, or lipid droplets, organelles critical for brown adipocyte function.

**Fig. 1.**
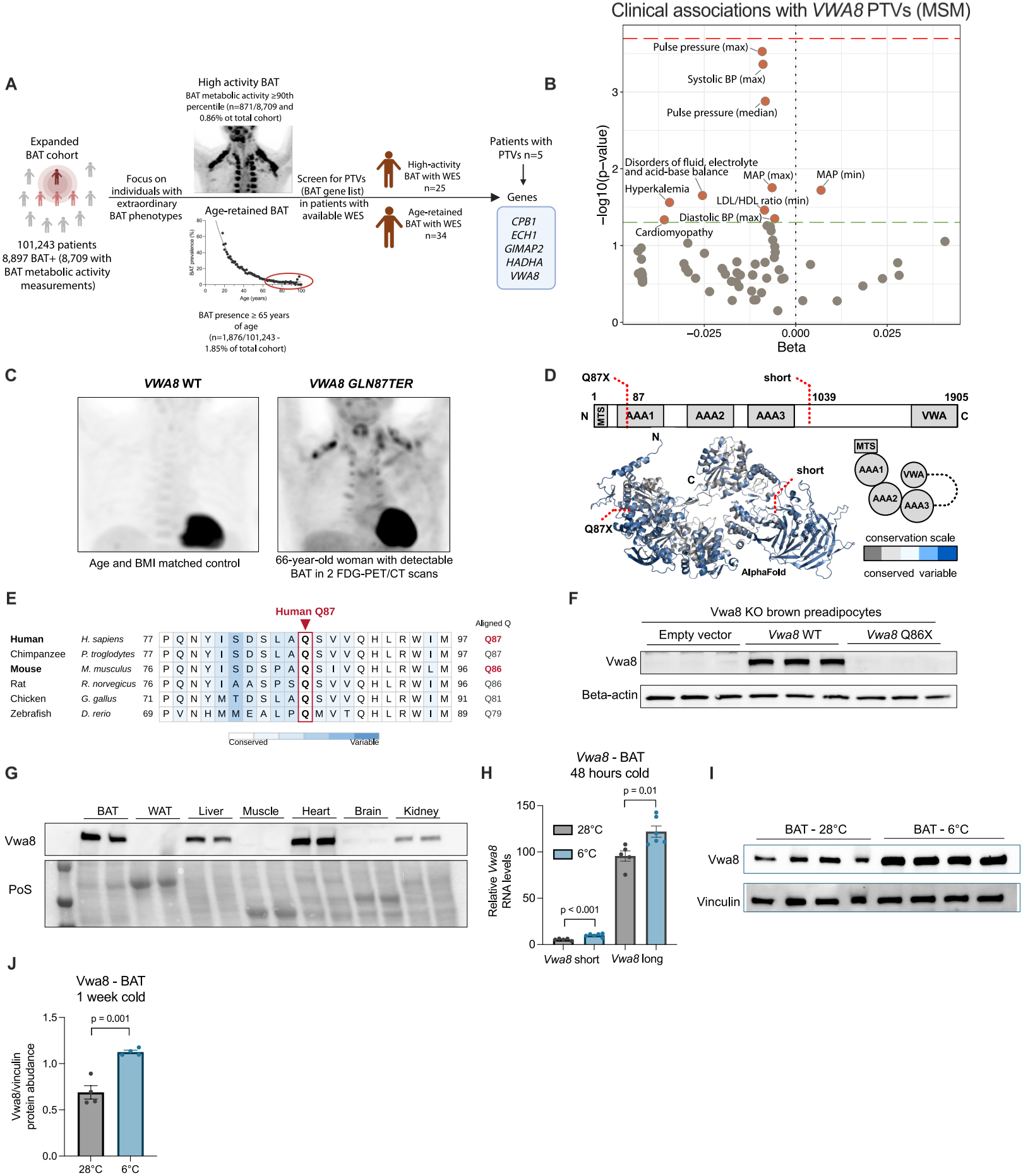
A rare-variant genetic discovery approach identifies VWA8 as a candidate regulator of human brown fat. (A) Schematic of the genetic discovery approach focusing on patients with extreme brown adipose tissue (BAT) phenotypes from our expanded BAT cohort. Patients with high BAT metabolic activity (≥90th percentile) or age-retained BAT (detectable BAT ≥65 years of age) who had available whole exome sequencing (WES) were screened for protein-truncating variants (PTVs) in a curated BAT gene list. (B) Associations of VWA8 PTVs with cardiometabolic traits in a multi-ancestry meta-analysis of the Mount Sinai Million Health Discoveries Program. The axes show the estimated effect (β) and −log₁₀ of the nominal P value. Green and red dashed lines indicate the nominal and false discovery rate (FDR) significance thresholds, respectively. (C) Representative ¹⁸F-fluorodeoxyglucose positron emission tomography–computed tomography (¹⁸F-FDG PET/CT) images from a 66-year-old woman heterozygous for VWA8 Gln87Ter and a control matched by age and body mass index. (D) Domain diagrams for the short and long VWA8 isoforms and an AlphaFold-predicted structure showing the position of the human Gln87Ter (Q87X) variant. Gray to blue denotes higher to lower sequence conservation. (E) Alignment of VWA8 orthologs showing the correspondence between human Gln87 and mouse Gln86. Shading indicates conservation according to the scale shown. (F) Western blot for VWA8 and β-actin in Vwa8 knockout mouse brown preadipocytes transduced with an empty vector (EV), wild-type (WT) Vwa8, or Vwa8 Gln86Ter (Q86X) (n=3). (G) Western blot for VWA8 across different mouse tissues. PoS, Ponceau S staining. (H) qPCR analysis of the long and short isoforms of Vwa8 in BAT from mice housed at 28°C or exposed to 6°C for 48 hours. (28°C n=5, 6°C n=6). (I and J) Representative Western blot (I) and quantification (J) of VWA8 in BAT from mice housed at 28°C or exposed to 6°C for 1 week. (n=4). In (H) and (J) points represent individual mice and bars show means ± SEMs. Statistical significance was calculated using unpaired Student’s t-test [(H) and (J)].

BAT metabolic activity in humans is statistically associated with decreased risk of cardiometabolic diseases (*14*). To investigate whether variants in these 4 genes are associated with cardiometabolic traits in population biobanks, we performed exploratory phenome-wide association studies (PheWAS) in the Mount Sinai Million Health Discoveries Program (MSM, 50K exomes) (fig. S1B). In a multi-ancestry meta-analysis, *VWA8* harbored rare PTVs with a gnomAD v4 PopMax minor allele frequency (MAF) < 1% with a cumulative minor allele count (cMAC) ≥ 10. The other 3 genes had cMAC < 10 so were excluded from this analysis. In this analysis, *VWA8* PTVs exhibited a nominal association with lower maximum pulse pressure (β = - 0.009, p = 0.0003, FDR adjusted p value = 0.054) and maximum systolic blood pressure (β = - 0.009, p = 0.0004, FDR adjusted p value = 0.054) (Fig. 1B) with a consistent direction of effect in all three ancestries. We observed the same direction of effect for most of the quantitative traits related to blood pressure and cholesterol without reaching FDR-adjusted significant p values (Fig. 1B and table S3). Overall, our observations support a potential role for *VWA8* PTVs in lower blood pressure, consistent with our prior observation that increased BAT metabolic activity is associated with reduced odds of hypertension (*14*).

The heterozygous carrier of the *VWA8* PTV identified in our BAT+ cohort, Gln87Ter (Q87X) (MAF: 1.875×10^-5^ in gnomAD v4 PopMax), was a 66-year-old woman exhibiting detectable BAT on 2 separate FDG-PET/CT scans, BMI of 22 kg/m^2^, no history of cardiometabolic disease, and a diagnosis of breast cancer (Fig. 1C). In the MSM biobank we identified 12 additional patients with *VWA8* Q87X, all heterozygous, of whom N=11 people had available clinical data (table S4). The average age for these patients was 68.7, and the prevalence of hypertension was 45% (5/11 individuals) (table S4), which was descriptively lower than population estimates in older adults (*32*), although the small number of carriers precludes robust inference. Additionally, we identified 2 more heterozygous carriers with available EHR data in the Mass General Brigham (MGB) Biobank (table S5). These patients were younger (47 and 61) and neither had a diagnosis of hypertension.

Next, we mapped the position of *VWA8* Q87X onto the AlphaFold-predicted structure of the human protein (*33*) (Fig. 1D). *VWA8* encodes a protein with multiple ATPases Associated with diverse cellular Activities (AAA+) domains that has been localized to the inner mitochondrial membrane in a mouse hepatocyte cell line (*34, 35*). VWA8 has not been previously studied in adipocytes. Long and short isoforms have been described, which arise from alternative splicing with shared ATPase domains in the N-terminus, and a VWA domain in the C-terminus unique to the long isoform (Fig. 1D).

To test whether *VWA8* Gln87Ter led to loss of the protein, we identified its mouse ortholog (*Vwa8* Gln86Ter – Q86X) via sequence conservation analysis and demonstrated this residue is highly conserved across multiple species (Fig. 1E). We used CRISPR-Cas9 to generate Vwa8 knockout (KO) mouse brown preadipocytes and rescued these cells with either a virally transduced empty vector (EV), *Vwa8* wild-type (WT) or *Vwa8* Q86X. Transduction with *Vwa8* Q86X resulted in a null allele (Fig. 1F). Therefore, we investigated in which tissues VWA8 is expressed, and whether knockdown of VWA8 could modulate the metabolic activity of BAT.

### VWA8 is enriched in mouse and human BAT and regulated by cold exposure in mice

We found that Vwa8 protein is enriched in mouse brown fat, heart and liver, compared to other metabolic tissues (Fig. 1G). In our reanalysis of transcriptomics from paired BAT and WAT human samples (*31*) we found that *VWA8* RNA levels were higher in brown fat (fig. S1C). Importantly, the expression of both *Vwa8* isoforms increases in BAT with 48 hours of cold exposure in mice (Fig. 1H). Moreover, the expression of the long isoform was higher than the short in BAT and in cultured primary brown adipocytes (Fig. 1H and fig. S1D). Given this finding, from here on we measured the RNA levels of the *Vwa8* long isoform unless otherwise stated. A longer cold challenge (1 week) resulted in a persistent increase in BAT Vwa8, both at the protein (Fig. 1I and J) and the RNA level (fig. S1E). Since brown fat is composed of multiple cell types, we analyzed available brown adipocyte-specific transcriptomic datasets comparing them at thermoneutrality versus cold conditions (*36, 37*). Importantly, isolated brown adipocytes exhibit a ∼3-fold upregulation in *Vwa8* even after 1 and 3 weeks of cold exposure (fig. S1F and S1G). Consistent with this, analysis of *in vitro* differentiated brown adipocytes showed a marked upregulation of *Vwa8* RNA levels over the time course of differentiation, with lower levels in the preadipocyte stage and increasing expression in mature, lipid-laden cells (fig. S1H). Collectively, our data support VWA8 as a brown adipocyte-enriched, cold-inducible protein, with a validated LOF variant in an individual with extreme BAT. Thus, we hypothesized this protein could act as a negative regulator of thermogenesis.

### Vwa8 Q86X knock-in mice exhibit enhanced BAT activity and thermogenesis

We proceeded to generate mice with a knock-in of the *Vwa8* Q86X variant using CRISPR-Cas9 gene editing (fig. S2A). Successful editing was confirmed in our founder heterozygous mouse (fig. S2B). Mice homozygous (Q86Xhom) and heterozygous (Q86Xhet) for this variant exhibited normal breeding patterns, and animals were born in the expected Mendelian ratios with no developmental issues or gross malformations. Their body weight was comparable to WT littermate controls on a chow diet (Fig. 2A and B). We confirmed that BAT and liver Vwa8 protein levels were ∼50% reduced in Q86Xhet mice and absent in the Q86Xhom (Fig. 2C and fig. S2C). First, to validate the phenotype observed in our index patient (heterozygous female carrier of *VWA8* Q87X), we performed a BAT glucose uptake assay in control and female knock-in mice after acclimation to thermoneutrality. This test is analogous to an FDG-PET/CT scan obtained for clinical purposes in humans at room temperature (*38*). Crucially, Q86Xhom mice exhibited ∼2-fold BAT glucose uptake compared to WT controls, with Q86Xhet mice showing a trend in the same direction (Fig. 2D). BAT lysates from homozygous mice also had increased levels of critical glycolytic markers such as hexokinase 2 (HK2) and the glucose transporter GLUT4, with heterozygotes showing similar trends (Fig. 2E to G).

**Fig. 2.**
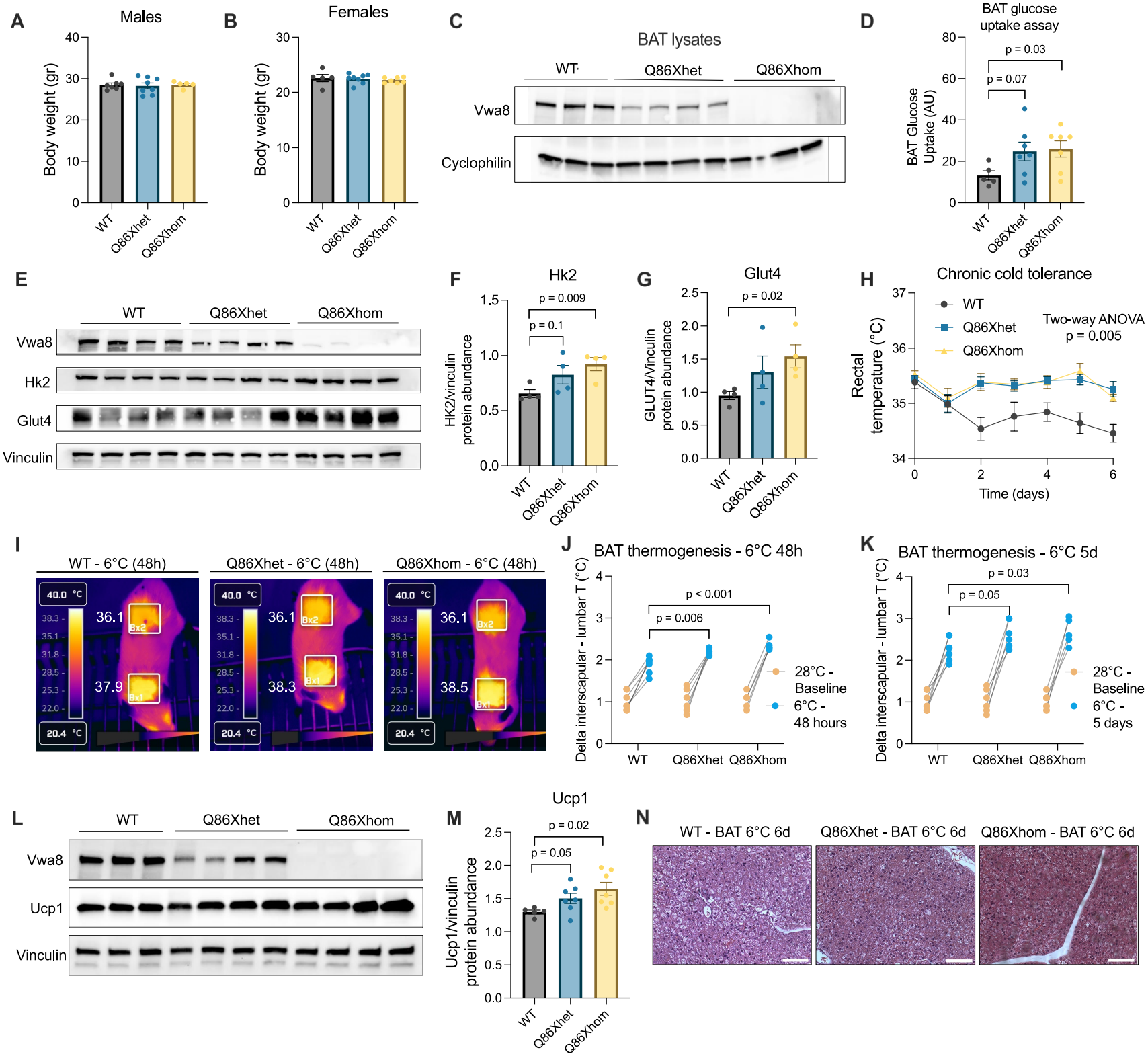
Vwa8 Gln86Ter knock-in mice exhibit enhanced BAT activity. (A and B) Body weights of 10-week-old chow-fed male (A) and female (B) WT, heterozygous (Q86Xhet), and homozygous (Q86Xhom) Vwa8 Gln86Ter knock-in mice [(Males – WT (n=7), Q86Xhet (n=8), Q86Xhom (n=5). Females – WT (n=5), Q86Xhet (n=8), Q86Xhom (n=7)]. (C) Western blot for VWA8 and cyclophilin in BAT lysates (WT n=3, Q86Xhet n=4, Q86Xhom n=3). (D) Glucose uptake per BAT lobe in female WT (n=5), Q86Xhet (n=7), and Q86Xhom (n=7) mice after acclimation to thermoneutrality (28°C) (TN) for 1 week. AU, arbitrary units. (E to G) Western blot for Vwa8, hexokinase 2 (Hk2), glucose transporter 4 (Glut4), and vinculin (E) and quantification of HK2 (F) and GLUT4 (G) in BAT. (n=4 per genotype). (H) Rectal temperature of female WT (n=5), Q86Xhet (n=7), and Q86Xhom (n=7) mice during 6 days of cold exposure (6°C). (I) Representative thermal images of mice after 48 hours of cold exposure. Boxes indicate the interscapular and lumbar regions used to assess BAT thermogenesis. (J and K) BAT thermogenesis at baseline (28°C) and after 48 hours (J) or 5 days (K) at 6°C (WT n=7, Q86Xhet n=6, Q86Xhom n=5). Connected data points represent measurements from the same animal, but statistical comparisons are made between genotypes. (L) Representative Western blot for Vwa8, Ucp1, and vinculin. (M) Quantification of Ucp1 in BAT after 6 days of cold exposure (WT n=5, Q86Xhet n=7, Q86Xhom n=7). (N) Representative hematoxylin and eosin (H&E) staining of BAT after 6 days at 6°C. Scale bars, 10 μm. Individual data points represent individual animals. Bars and time course summaries show ± SEMs. Statistical analysis was performed using two-way analysis of variance (ANOVA) (H) and unpaired Student’s t-tests [(D), (F), (G), (J), (K), (M)].

Next, we tested whether thermogenic fat function was altered with Vwa8 LOF. Vwa8 Q86X female mice exhibited improved cold tolerance compared to controls upon acute (6 hours) (fig. S2D) and chronic (6 days) (Fig. 2H) cold exposure, with their core body temperature being ∼ 1 to 1.5°C higher than WT after the chronic experiment. We additionally assessed BAT thermogenesis using thermal imaging. Upon acute cold exposure, BAT thermogenesis was increased in Q86Xhom mice, while Q86Xhet exhibited a trend in the same direction (fig. S2E to H). Upon chronic cold stress (48 hours and 5 days) both heterozygous and homozygous knock-in mice continued to exhibit ∼10-20% increased BAT thermogenesis (Fig. 2I to K and fig. S2I to L). Molecular analyses on BAT tissue showed that Vwa8 Q86X mice had higher uncoupling protein 1 (Ucp1), the key mediator of thermogenesis in brown adipocytes, after 6 days of cold exposure (Fig. 2L and M). Histological examination also revealed smaller lipid droplets in Q86Xhet and Q86Xhom relative to control mice (Fig. 2N).

### BAT-specific Vwa8 knockout leads to increased BAT activity

To investigate whether the phenotype we observed in Vwa8 Q86X mice was due to direct Vwa8 LOF in brown adipocytes versus secondary to effects on other tissues, we generated BAT-specific Vwa8 knockout mice (BAT Vwa8KO). Since there is no validated Vwa8 floxed model, we utilized CRISRP-Cas9 knock-in mice crossed to adiponectin-Cre and then injected adeno-associated virus (AAVs) with guide RNAs targeting Vwa8 directly into their interscapular BAT (*39*) (Fig. 3A). We observed a near complete loss of Vwa8 protein in the BAT of these animals (Fig. 3B), but not in liver (fig. S3A). Male BAT Vwa8KO mice did not exhibit changes in body weight (Fig. 3C) and showed significantly improved glucose tolerance on a chow diet (Fig. 3D). Similar to Vwa8 Q86X mice, Vwa8 deletion in brown adipocytes resulted in a ∼60% increased glucose uptake in BAT when assayed at room temperature (Fig. 3E). Upon a cold challenge, BAT Vwa8KO male mice exhibited improved cold tolerance after 6 and 48 hours (fig. S3B and Fig. 3F) as well as enhanced BAT thermogenesis after 6 hours (fig. S3C to F) and 48 hours (Fig. 3G and H and fig. S3G and H). BAT Ucp1 protein levels were also higher in these mice upon cold exposure (Fig. 3I and J). Finally, we extracted brown fat from BAT Vwa8KO mice and controls after acute 6°C exposure and performed tissue respirometry. Consistent with our other observations, KO mice exhibited ∼50% increase in BAT oxygen consumption (Fig. 3K).

**Fig. 3.**
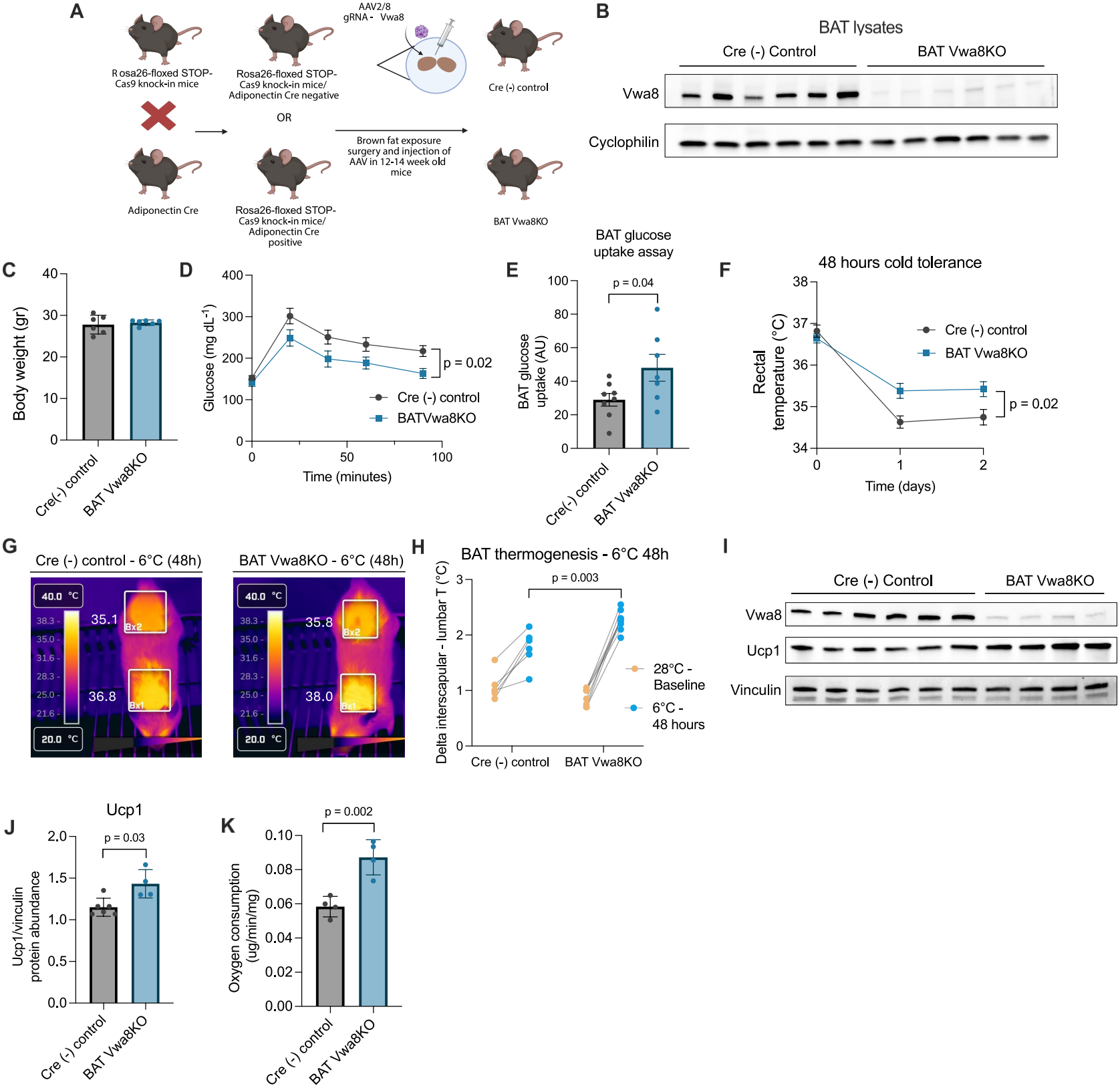
BAT-specific ablation of Vwa8 enhances brown fat function. (A) Schematic of the generation of BAT-specific Vwa8 knockout (BAT Vwa8KO) mice. Rosa26-floxed STOP-Cas9 knock-in mice with or without adiponectin-Cre were injected directly into interscapular BAT with adeno-associated virus (AAV2/8) encoding a guide RNA targeting Vwa8 at 12 to 14 weeks of age. Cre-negative littermates received the same virus and served as controls. (B) Western blot for Vwa8 and cyclophilin in BAT from Cre (-) negative control and BAT Vwa8KO mice. (n=6 per genotype). (C) Body weights of male control and BAT Vwa8KO mice. (n=6 per genotype). (D) Glucose tolerance test in male control and BAT Vwa8KO mice maintained on a standard chow diet (n=6 per group). (E) Glucose uptake in BAT from male control and BAT Vwa8KO mice on a chow diet at room temperature. (Cre (-) control n=8, BAT Vwa8KO n=7). (F) Rectal temperature of male control and BAT Vwa8KO mice during 48 hours of cold exposure (6°C) (Cre (-) control n=6, BAT Vwa8KO n=5). (G) Representative thermal images of control and BAT Vwa8KO mice after 48 hours of cold exposure. (H) BAT thermogenesis at baseline (28°C) and after 48 hours at 6°C. (Cre (-) control n=6, BAT Vwa8KO n=8). Connected data points represent measurements from the same animal, but statistical comparisons are made between genotypes. (I and J) Western blot for Vwa8, Ucp1, and vinculin (I) and quantification of Ucp1 (J) in BAT after cold exposure for 6 days. (Cre (-) control n=6, BAT Vwa8KO n=4) (K) Ex vivo oxygen consumption of BAT isolated from control and BAT Vwa8KO mice after 2 hours at 6°C, normalized to tissue weight (n=4 per genotype). Individual data points represent data from a single animal and group summaries show means ± SEMs. Statistical analysis was performed using two-way analysis of variance (ANOVA) [(D) and (F)] and unpaired Student’s t-test [(E), (H), (J), (K)].

### Vwa8 regulates brown adipocyte function in vitro and interacts with actin regulators

Previous studies in hepatocytes showed that VWA8 localizes to the inner mitochondrial membrane (*34*). To understand the mechanism through which this protein regulates thermogenic function, we studied its cellular localization in brown adipocytes. Fractionation experiments in BAT from mice housed at thermoneutrality (TN) versus cold revealed that Vwa8 is present in purified BAT mitochondria and is partially protected from trypsin digestion, as was the matrix-facing mitochondrial protein Atp5a1 (Fig. 4A). Vwa8 was also detected in the cytosolic fraction. We then overexpressed a FLAG-tagged Vwa8 construct in brown adipocytes followed by immunofluorescence and demonstrated partial but not complete colocalization of Vwa8 with Atp5a1 (Fig. 4B). Together with previous reports of VWA8 enrichment in peroxisomes (*40*), these findings raise the possibility that VWA8 occupies multiple cellular compartments.

**Fig. 4.**
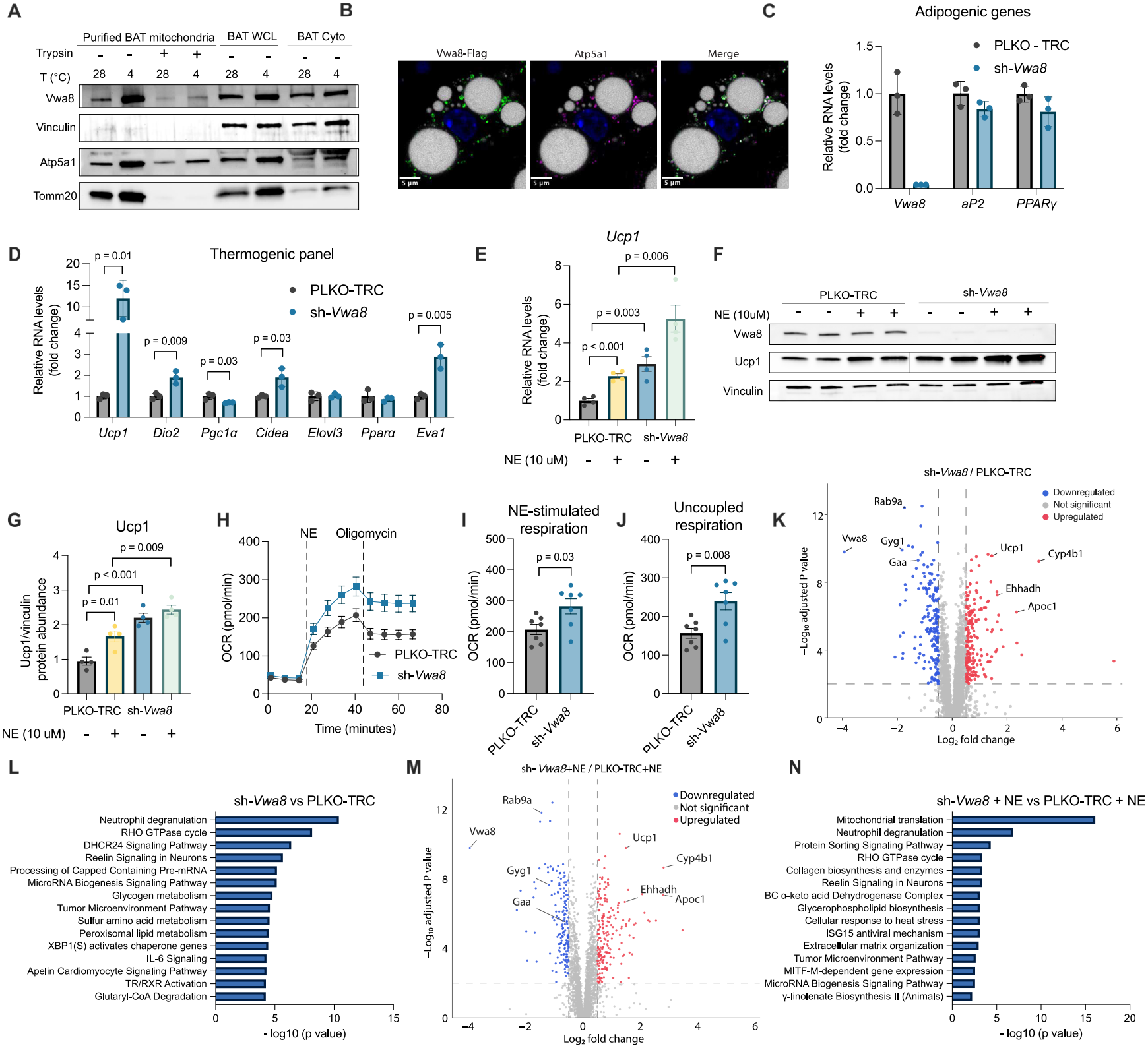
Vwa8 knockdown enhances thermogenic gene expression and brown adipocyte uncoupled respiration. (A) Western blot for Vwa8, vinculin, ATP5A1 and TOMM20 in whole-cell lysates (WCL), cytosolic fractions (Cyto), and purified mitochondria from BAT of mice housed at 28°C or exposed to 4°C. Purified mitochondria were treated with or without trypsin. (B) Representative confocal microscopy images of differentiated brown adipocytes expressing FLAG-tagged Vwa8 (long isoform), stained for FLAG (green), mitochondrial marker Atp5a1 (magenta), neutral lipids (LipidTOX – in gray/white), and DAPI (blue). Scale bars, 5 μm. (C and D) qPCR for Vwa8 and adipogenic markers (C) and thermogenic genes (D) in primary brown adipocytes transduced with an shRNA targeting Vwa8 (sh-Vwa8) or control (pLKO-TRC) (n=3 per genotype). (E) qPCR for *Ucp1* in control and Vwa8 KD brown adipocytes at baseline or treated with norepinephrine (NE; 10 μM) for 6 hours (n=4 per condition). (F and G) Representative Western blot for Vwa8, Ucp1, and vinculin (F) and quantification of Ucp1 (G) in control and Vwa8 knockdown brown adipocytes at baseline or treated with NE (10 μM) for 16 hours (n=4 per condition). (H-to J) Oxygen consumption rate (OCR) normalized to non-mitochondrial respiration in control and Vwa8 knockdown brown adipocytes upon sequential addition of NE (10 μM) and oligomycin (3 μM). (I) Quantification of NE peak respiration (J) Quantification of mean OCR during oligomycin (n=7 per genotype). (K and M) Volcano plots for quantitative proteomics comparing Vwa8-knockdown and control cells under basal conditions (K) or after 16 hours of NE stimulation (M). Red and blue denote increased and decreased protein abundance, respectively, at Tukey-adjusted P < 0.01 and absolute log₂ fold change > 0.5 (n = 4 biological replicates per group). Differential abundance was assessed by one-way analysis of variance followed by Tukey-adjusted contrasts. (L and N) Pathway enrichment analysis of differentially abundant proteins in Vwa8 knockdown versus control brown adipocytes under basal conditions (L) or after NE stimulation (N). The x axis represents −log₁₀(P) for pathway enrichment. Individual points in (C to E), (G), (I), and (J) represent biological replicates. Group summaries show means ± SEM. Statistical significance was calculated using unpaired Student’s t-test [(C to E), (G), (I), and (J)].

To define the specific function of Vwa8, we performed LOF experiments with *in vitro* differentiated primary brown adipocytes (fig. S4A). We successfully knocked down Vwa8 using shRNA without affecting differentiation potential or expression of adipogenic markers (Fig. 4C). Loss of *Vwa8* led to increased RNA levels of a panel of brown adipocyte enriched genes, including *Dio2*, *Cidea*, and *Eva1* (Fig. 4D). Moreover, Vwa8 KD brown adipocytes had a ∼3-fold increase in RNA levels of *Ucp1* compared to control at baseline, and ∼2.3-fold increase upon stimulation with norepinephrine (NE) (Fig. 4E). Importantly, these cells also exhibited increased expression of creatine kinase B (*Ckb*), the key mediator of the futile creatine cycle that also drives thermogenesis in brown adipocytes (fig. S4B) (*41*). The changes in Ucp1 expression were validated at the protein level (Fig. 4F and G) and led to enhanced NE-stimulated respiration (∼40% increase) and uncoupled cellular respiration (∼50% increase) in Vwa8 KD cells when assayed by plate-based respirometry (Fig. 4H to J). Interestingly, we did not detect differences in the abundance of electron transport chain (ETC) protein complexes or maximal respiratory capacity when assayed by plate-based respirometry in the same experiment (fig. S4C to F).

To investigate the molecular pathways regulated by Vwa8, we performed quantitative proteomic profiling on whole cell lysates from Vwa8-KD brown adipocytes and controls, in the presence or absence of NE stimulation. Principal component analysis (PCA) revealed distinct clustering of control and Vwa8 KD brown adipocytes under basal and stimulated conditions, suggesting significant remodeling of the proteome in these conditions (fig. S4G). First, we focused on differentially expressed proteins (DEP) in KD versus control cells in unstimulated conditions and, as expected, found that Vwa8 was among the most downregulated proteins, while Ucp1 was among the top upregulated proteins (Fig. 4K). There was a total of 362 DEPs, with 194 upregulated and 168 downregulated in Vwa8 LOF cells (Fig. 4K). Pathway analysis of these proteins revealed enrichment for pathways such as the RHO GTPase cycle, glycogen metabolism, and peroxisomal lipid metabolism (Fig. 4L). When comparing Vwa8 KD versus control upon NE stimulation, we identified 365 DEPs, with 199 upregulated and 166 downregulated in Vwa8 KD cells (Fig. 4M). Like baseline conditions, one of the top enriched pathways was the RHO GTPase cycle. We also detected enrichment in pathways like mitochondrial translation and cellular response to heat stress (Fig.4N). Overall, these data support broad proteomic changes in brown adipocytes with Vwa8 LOF, with specific changes in the abundance of proteins related to cytoskeletal organization and metabolic pathways.

Compared to the long isoform, the short isoform of VWA8 lacks a large portion of the C-terminus, including the canonical VWA domain (Fig. 1D). (*34*). To assess whether these two isoforms have functionally distinct roles in brown adipocytes and to establish key domains for Vwa8 function, we overexpressed each of them in brown adipocytes via lentiviral transduction (fig. S5A). We confirmed selective overexpression via primers that amplified the Vwa8 long isoform exclusively (Fig. 5A). The increase in Vwa8 expression did not affect differentiation or adipogenic markers. However, overexpression of the long isoform specifically was sufficient to cause a ∼90% downregulation of thermogenic genes such as *Ucp1* and *Cidea* (Fig. 5B).

**Fig. 5.**
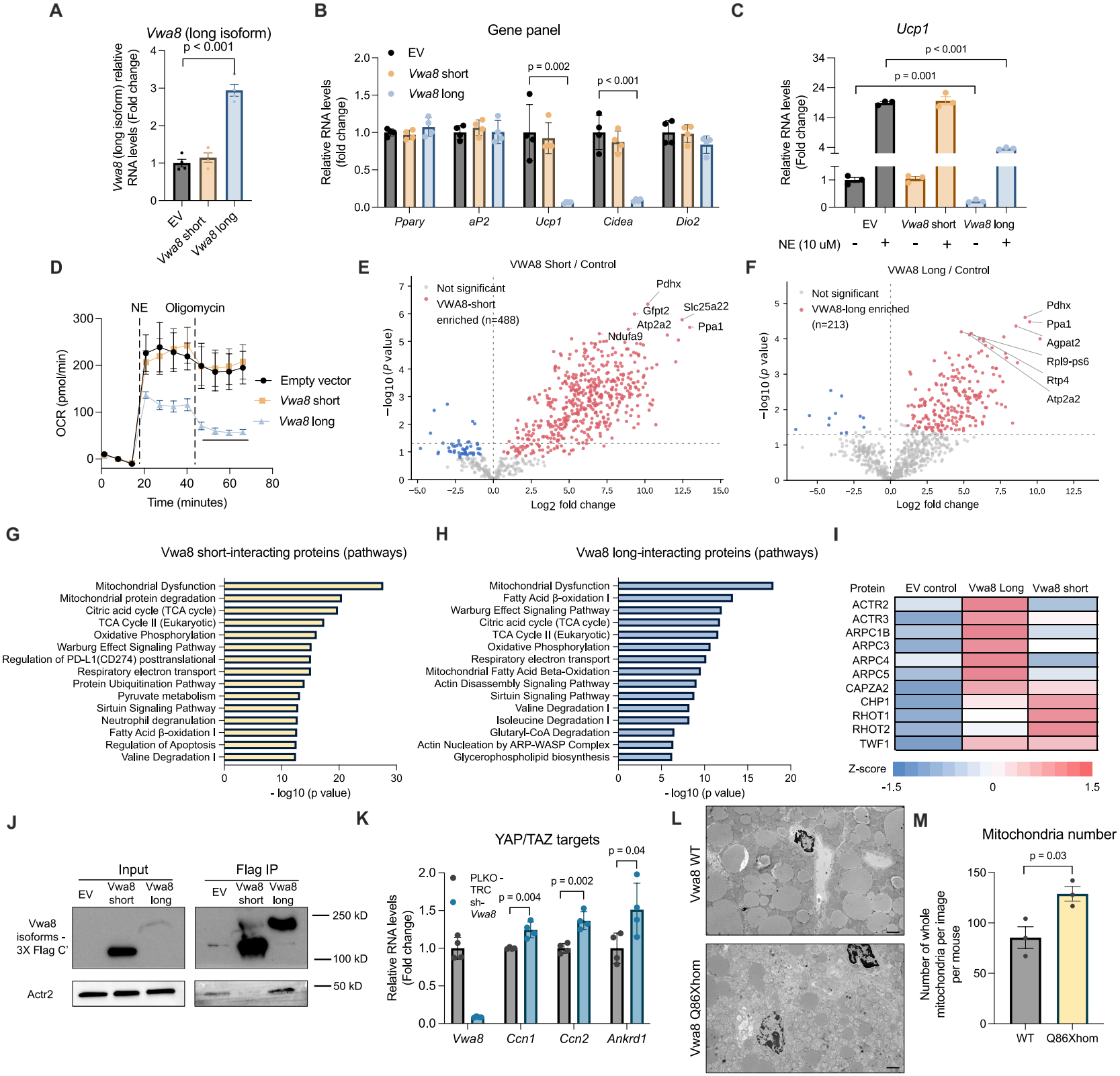
**The long isoform of VWA8 suppresses brown adipocyte respiration and associates with actin-regulatory proteins**. (A and B) qPCR for the long Vwa8 transcript (A) and adipogenic and thermogenic markers (B) in primary brown adipocytes transduced with empty vector (EV), short VWA8, or long VWA8 (n=4). (C) qPCR for *Ucp1* RNA levels in brown adipocytes expressing the indicated Vwa8 isoforms or an EV, treated with or without NE (10 μM) for 6 hours (n=3 per condition). (D) OCR in brown adipocytes expressing the indicated Vwa8 isoforms or an EV upon sequential addition of NE (10 μM) and oligomycin (3 μM) (n=6 per genotype). (E and F) Volcano plots comparing short (E) or long (F) FLAG-tagged VWA8 with EV by affinity purification–mass spectrometry (AP-MS, n = 3 biological replicates per group). The axes show log₂ fold enrichment and −log₁₀ of the nominal P value from two-sample t tests. Red dots identify candidate enriched proteins that passed the statistical, detection, and contaminant filters described in Materials and Methods (488 short-isoform and 213 long-isoform candidates). (G and H) Pathway enrichment analysis of candidate Vwa8-short–associated (G) and Vwa8-long–associated (H) proteins. The x axis represents −log₁₀(P) for pathway enrichment. (I) Heatmap showing protein-abundance mean z scores for Actin Disassembly Signaling Pathway proteins in EV, Vwa8 long and Vwa8 short pulldowns. (J) Representative Western blots for FLAG-tagged VWA8 isoforms and actin-related protein 2 (ACTR2) in whole-cell lysates (input) and FLAG immunoprecipitates (FLAG IP) from brown adipocytes expressing the indicated VWA8 isoforms or an EV. (K) qPCR for Vwa8 and YAP/TAZ transcriptional target genes in control (pLKO-TRC) and Vwa8 knockdown (sh-Vwa8) brown adipocytes (n=4 per genotype). (L) Representative transmission electron microscopy images of BAT from wild-type (WT) and homozygous Vwa8 Gln86Ter (Q86Xhom) mice. Scale bars, 2μm. (M) Quantification of the number of whole mitochondria per image (n=3 mice per genotype, mean of 9 images per mouse) in BAT from WT and Q86Xhom mice. Group summaries in (A to D), (K), and (M) show means ± SEM. Points in (A to C) and (K) represent biological replicates. Statistical significance was calculated using unpaired Student’s t-test [(A), (B), (C), (K), (M)].

Importantly, this effect was not observed with the short isoform. Similarly, only overexpression of the Vwa8 long isoform reduced *Ucp1* RNA levels by ∼5-fold upon NE stimulation (Fig. 5C) and significantly attenuated NE-stimulated and uncoupled cellular respiration (Fig. 5D and fig. S5B and C). These data highlight a potential role for the VWA domain or other domains in the C-terminal region of the protein to regulate brown adipocyte activity.

To further explore the molecular mechanisms underlying Vwa8 function in brown adipocytes, we performed affinity purification coupled to mass spectrometry (AP-MS) following overexpression of 3X FLAG-tagged long and short Vwa8 isoforms or an empty-vector (EV) control in brown adipocytes. We first confirmed that the 3X Flag construct in the C terminus of these proteins did not modify their effect on *Ucp1* RNA levels when overexpressed in brown adipocytes (fig. S5D). PCA of the AP-MS proteomic profiles revealed separation among the three groups; however, given the differences in the degree of expression of both isoforms, the observed variance could reflect both quantitative differences in protein recovery and isoform-associated protein interactions (fig. S5E). We first compared each isoform to EV and filtered enriched proteins based on their AP-MS detection in replicates, peptide count, and cross-referenced to the CRAPOME database (see methods). This identified 488 candidate VWA8 short isoform-associated proteins and 213 candidate VWA8 long isoform-associated proteins (Fig. 5E and F). Pathway enrichment analysis of these two sets of proteins identified several mitochondrial processes, including oxidative phosphorylation, mitochondrial dysfunction, and fatty acid beta oxidation (Fig. 5G and H).

Given that the VWA8 long isoform selectively impaired uncoupled respiration, we then looked for proteins that specifically enriched with the long and not the short isoform. Notably, the VWA8 long isoform-associated proteome was also enriched for pathways related to actin cytoskeletal organization, including actin assembly processes and actin nucleation by the ARP-WASP complex (Fig. 5H). These findings were particularly interesting given the enrichment of RHO GTPase-related pathways, which are known to activate actin polymerization, in the Vwa8 loss-of-function proteomic analyses under both basal and NE-stimulated conditions (Fig. 4K to N).

Analysis of the proteins belonging to the actin signaling pathway revealed several subunits of the Arp2/3 complex (ACTR2, ACTR3, ARPC1B, ARPC3, ARPC4, ARPC5) (Fig. 5I), a key regulator in the nucleation of actin networks (*42*). Interestingly, these proteins were found to be interacting with the Vwa8 long isoform exclusively, despite its overall lower expression levels than for the short isoform in this experiment. We independently confirmed via Western blot that one of the Arp2/3 complex proteins, ACTR2, was enriched in the Vwa8 long isoform pulldown (Fig. 5J).

Actin cytoskeletal dynamics have been implicated in the regulation of thermogenic gene expression through the transcriptional coactivators YAP and TAZ (*43*). Consistent with a model whereby VWA8 represses YAP/TAZ transcriptional activity, Vwa8 KD brown adipocytes exhibited increased RNA levels of the canonical YAP/TAZ target genes *Ccn1, Ccn2, and Ankrd1* (Fig. 5K). In addition to regulating mechanosensitive transcription, actin dynamics play a role in mitochondrial remodeling and motility, a process that contributes to thermogenic activation in brown adipocytes (*44, 45*). Ultrastructural analysis of BAT from homozygous Vwa8 Q86X mice by transmission electron microscopy revealed a ∼50% increase in the number of mitochondria (Fig. 5L and M) and a ∼70% increase in the area occupied by mitochondria per image compared to WT mice (fig S5F and S5G). There were no significant changes in mitochondrial morphology and a trend towards smaller lipid droplets; however, this was not statistically significant (fig. S5H to K). Collectively, these findings suggest that VWA8 regulates BAT activity by suppressing thermogenic gene expression and uncoupled respiration. This phenotype could be mediated by the interaction of VWA8 with actin-regulatory proteins that can influence mitochondrial remodeling and cytoskeletal organization, which in turn triggers mechanosensitive transcriptional regulators.

## Discussion

Despite extensive experimental data in animal models that BAT directly regulates metabolism, the role of this tissue in adult human physiology remains a key point of debate in the field (*46, 47*). The study of human genetics can provide key evidence to resolve this controversy. The identification of functional genetic variants that regulate BAT function and cardiometabolic phenotypes could support a causal role for BAT in modulating human metabolism. This study employed a rare-germline variant discovery approach focusing on individuals with extreme phenotypes, which allowed us to uncover *VWA8* as a high-priority candidate. We demonstrated that a high-impact variant identified in one such individual led to enhanced BAT glucose activity and thermogenic activity in a mouse model, recapitulating the human phenotype. Our BAT-specific Vwa8 KO model and *in vitro* LOF experiments confirmed this phenotype is due to direct regulation of thermogenesis in brown adipocytes. Finally, we demonstrate VWA8 modulates NE-induced oxygen consumption in these cells.

Phenotype-driven, rare germline variant approaches to discover genetic regulators of metabolic traits led to the discovery of PCSK9 and ANGPTL3 as genetic regulators of lipid homeostasis in humans, findings that were translated into new therapies for patients with hypercholesterolemia (*48, 49*). Given that FDG-PET/CT scans are the gold standard for detecting BAT, developing large-scale studies to identify genetic regulators of this tissue is not currently possible. Our large, expanded BAT cohort (*14*) offered an alternative approach to study individual patients with extraordinary phenotypes coupled with WES to identify high-impact variants in BAT-enriched genes. Moreover, candidates were cross-referenced with another large genetic dataset by evaluating associations with cardiometabolic traits. We used cellular and mouse models to validate that our main candidate, *VWA8,* is a negative regulator of BAT. This demonstrates the power of our genetic approach and provides a platform for the identification of other candidate genes. Given the nature of this pipeline, there is a bias towards identifying negative regulators of brown adipocyte thermogenesis; however, future pipelines screening for gain-of-function (GOF) variants could overcome this limitation. Additionally, patients in our cohort underwent 18F-FDG-PET–CT scans for clinical purposes with no prior cold exposure, potentially underestimating BAT prevalence and peak activity.

The identification of a PTV (Q87X) in *VWA8* in a patient with age-retained BAT raises the possibility that LOF of this gene influences the maintenance of BAT metabolic activity throughout life. In humans, aging is associated with diminished BAT activity, reduced *UCP1* expression, and impaired sympathetic activation of BAT (*14, 15, 50, 51*). We demonstrate that VWA8 LOF leads to enhanced Ucp1 expression and NE-stimulated uncoupled respiration, which could provide a molecular explanation for the presence of active BAT in our index patient. PTVs in VWA8 were also associated with lower blood pressure measurements and given our previous findings in mice and humans (*14, 52*), we propose this could be due to enhanced BAT activity. However, the direct mechanistic link remains to be elucidated. It is also possible given the high expression of Vwa8 in the heart, that the blood pressure findings are secondary to direct effects in the cardiovascular system.

We describe for the first time a role for VWA8 in regulating whole-body physiology. Our mice with a whole-body knock-in of *Vwa8 Q86X* (ortholog of the variant found in our index patient) exhibit generalized loss of the protein, as well as increased BAT glucose uptake and cold tolerance. Prior studies had described a role for VWA8 in hepatocytes, where LOF led to increased mitochondrial respiration *in vitro* (*53*). Our BAT-specific KO model confirmed that the enhanced BAT activity phenotype was due to LOF in brown adipocytes. Given the high expression of Vwa8 in heart and liver, future studies using conditional KOs for these tissues are warranted. Importantly, we did not observe deleterious cardiac or hepatic phenotypes in our whole-body model even under significant cold stress. This suggests a therapeutic opportunity in the development of VWA8 inhibitors or siRNA, with the goal of increasing BAT activity and treating cardiometabolic disease.

Like prior work in hepatocytes (*34*), we describe that Vwa8 is enriched in mitochondria from brown adipocytes. Our knockdown and overexpression experiments demonstrated a role for Vwa8 in suppressing thermogenic gene expression and brown adipocyte uncoupled respiration. This is analogous to prior findings where Vwa8 LOF led to an increase in the abundance of mitochondrial respiratory chain components and enhanced mitochondrial oxidative capacity (*53*). The authors of this work proposed this was secondary to a global mitochondrial compensatory response to higher reactive oxygen species (ROS) production. In our *in vitro* KD system, we observe upregulation of Ucp1 expression and activity, with no overall changes in mitochondrial response or abundance of ETC components. This is mediated by the long isoform of Vwa8, which suggests a key role for the C-terminal region of the protein, that also mediates its unique interaction with actin-regulatory proteins. Actin cytoskeletal dynamics regulate both mitochondrial architecture and thermogenic gene expression (*43, 44*). In brown adipocytes, adrenergically induced mitochondrial fragmentation enhances uncoupled respiration (*45*), whereas actomyosin-mediated tension promotes thermogenic gene expression through the transcriptional coactivators YAP and TAZ (*43*). Interestingly, BAT from homozygous Vwa8 Q86X mice exhibited an increased number of mitochondria. Together with the preferential association of the long isoform of VWA8 with actin-regulatory proteins and the increased expression of YAP/TAZ target genes upon VWA8 depletion, these findings raise the possibility that VWA8 coordinates mitochondrial architecture and mechanosensitive transcriptional programs to regulate brown adipocyte thermogenesis.

In conclusion, genetic data from humans with extraordinary BAT phenotypes led to the identification of VWA8 as a validated genetic regulator of BAT. The expansion of our systems approach and genetic discovery pipeline could also enable the discovery of other candidate genes and variants associated with BAT mass and function. Our cellular and animal models demonstrate that VWA8 negatively regulates brown adipocyte activity *in vitro* and *in vivo*, making it an attractive target for therapeutic intervention. Further studies in additional cohorts are needed to establish the contribution of functional variants in VWA8 and other BAT genes to protection from cardiometabolic disease.

## Acknowledgments

We thank Dr. Henrik Molina and Christopher Peralta from the Rockefeller University Proteomics Resource Center for their support with mass spectrometry experiments and data analysis. We thank Dr. Tobias Becher for his scientific and technical input. We acknowledge the use of the Integrated Genomics Operation Core (RRID: SCR_027801 - MSK). This work was further supported by the Bio-Imaging Resource Center, CRISPR and Genome Editing Resource Center, Transgenic and Reproductive Technology Resource Center, and the Laboratory of Comparative Pathology at the Rockefeller University. We thank all members of the Laboratory of Molecular Metabolism and members of the Leducq CardioBAT Network for lively discussions and intellectual exchange. We thank Joseph Schmeltz for extraction of data from the EHR. Some illustrations were created with BioRender (https://biorender.com). This work was supported in part through the computational and data resources and staff expertise provided by Scientific Computing and Data at the Icahn School of Medicine at Mount Sinai and was supported by the Clinical and Translational Science Awards (CTSA) grant UL1TR004419 from the National Center for Advancing Translational Sciences.

## Funding

This study was supported by:

National Center for Advancing Translational Sciences (NCATS), (NIH) Clinical and Translational Science Award (CTSA) program grant #UL1 TR001866 (N.G.-B)

Burroughs Wellcome Weill Cornell Physician Scientist program (N.G.-B)

Career Award for Medical Scientists from the Burroughs Wellcome Fund (N.G.-B) Revson Senior Scientist Fellowship (N.G.-B)

Leducq Foundation (21CVD01) (N.G.-B, K.P., L.R.P.d.C., K.M., A.A., M.E.K., Y.I., K.L., I.S.F.)

The Charles Bronfman Institute for Personalized Medicine (M.E.K. and Y.I.) NIH/NCI F32 Fellowship – F32CA284727 (T.K.H.)

NIH R35 GM130234 (T.M.K.)

Novo Nordisk Foundation Postdoctoral Fellowship #NNF19OC0055021 (K.P.) Elizabeth Hall Janeway Award from the Kellen Women’s Entrepreneurship Fund (K.P.) NIH R01-164811 (R.M.G.)

NIH DP1 DK139983 (P.C.)

## Author contributions

Conceptualization: N.G.-B., P.C.

Methodology: N.G.-B., K.P., L.R.P.d.C, A.P., R.M.G., L.K., M.E.K., T.K., I.S.F., Y.I., R.L., P.C.

Investigation: N.G.-B., K.P., L.R.P.d.C, R.A., K.M., A.A., M.E.K., A.H., T.H., J.A.B, N.K., R.X., G.P., K.L., A.S., M.F.H.

Visualization: N.G.-B., L.R.P.d.C, R.A., A.A.

Funding acquisition: N.G.-B., P.C.

Project administration: N.G.-B., P.C.

Supervision: N.G.-B., A.P., R.M.G., L.K., M.E.K., T.K., S.F., Y.I., R.L., P.C.

Writing – original draft: N.G.-B.

Writing – review & editing: all authors.

## Data, code, and materials availability

Summary data supporting the findings of this study are included in the main text and supplementary materials. The underlying experimental data, raw and processed mass spectrometry datasets, and custom code used for electron microscopy image analysis will be deposited in appropriate public repositories before publication. Access to individual-level human clinical and genomic data is subject to institutional review and applicable data-sharing agreements to protect participant confidentiality. Mouse models, cell lines, and plasmids generated in this study will be made available through the corresponding authors, subject to applicable institutional material transfer agreements.

## Materials and Methods

### Human studies and experimental design

We leveraged our previously established expanded BAT cohort, comprising 101,243 adult patients who underwent clinical 18F-fluorodeoxyglucose positron emission tomography–computed tomography (18F-FDG PET/CT) at Memorial Sloan Kettering Cancer Center (MSK) (*14*). Most of the patients were being treated for cancer or under active surveillance post treatment. The parent cohort study was approved by the MSK Institutional Review Board (protocol 17-581). Patients with detectable BAT in at least one scan were designated BAT+ (n = 8,897). BAT metabolic activity was quantified using our previously described semi-automated machine learning-based approach and was defined as the product of BAT volume (ml) and mean standardized uptake value (*14, 25*). Total and depot-specific BAT metabolic activity measurements were obtained in 8,709 patients. Individuals with extreme BAT phenotypes were defined as follows: high-activity BAT (≥ 90^th^ percentile BAT metabolic activity from the 8,709 patients with available measurements) and/or age-retained BAT (BAT presence ≥ 65 years of age – 1,876 from the full 101,243 patient cohort). Next, we screened these patients for available whole exome sequencing (WES). We identified 25 distinct individuals with high-activity BAT, and 34 with age-retained BAT.

### Generation of a BAT gene list

To establish a list of genes enriched in BAT, we compiled genes from previously published transcriptomic datasets of human and mouse BAT (BATLAS) (*26*), as well as genes enriched in mouse BAT relative to other tissues in the BioGPS dataset (*27*), and in mouse BAT relative to visceral adipose tissue based on transcriptomic and microarray analyses (*29, 30*). We additionally reanalyzed publicly available transcriptomic data from paired human BAT and WAT samples (GEO accession GSE113764) (*31*). The deposited expression values (RPKM) were averaged across transcripts to obtain gene-level values. To reduce sample heterogeneity, such as WAT contamination of BAT biopsies, samples were filtered on expression of the thermogenic marker UCP1 and the white adipocyte marker LEP using empirically chosen RPKM thresholds. BAT samples were retained if UCP1 > 250 and LEP < 100 RPKM, and WAT samples were retained if UCP1 <10 and LEP> 150 RPKM. Five BAT and five WAT samples met these criteria. Because the retained BAT and WAT samples came largely from different individuals, differential expression was assessed with an unpaired two-tailed Welch’s t-test on log2 (RPKM). BAT-enriched genes were defined as those with log2 fold change (BAT/WAT) > 1 and P < 0.05, yielding 311 genes, including canonical BAT markers such as UCP1, CIDEA, CKB, and DIO2. Gene identifiers were harmonized across datasets and duplicate genes were removed, resulting in a list of 484 distinct genes (Table S1).

### Analysis of VWA8 expression in paired human BAT and WAT

We analyzed published RNA sequencing data from paired human BAT and WAT biopsies (*31*) (GEO accession GSE113764). For each participant with measurements in both depots, we extracted normalized VWA8 RNA expression values and compared BAT and WAT using a paired Student’s t test, with each of the 15 participants contributing one matched pair. Data are presented as means ± SEM.

### Selection of rare high-impact variants in BAT+ patients, exome capture and whole exome sequencing analysis

Germline variants in genes belonging to our BAT gene list were screened for predicted high-impact protein-truncating variants (PTVs). Five individuals carrying PTVs in five distinct genes were identified (Table S2). For WES processing, DNA was extracted from blood samples from these patients collected at MSKCC and subjected to genetic sequencing at the Integrated Genomics Operation Core (IGO); summary sequencing statistics by capture kit are in Table S6.

After PicoGreen quantification and quality control by Agilent BioAnalyzer, 200-500 ng of DNA were used to prepare libraries using the KAPA Hyper Prep Kit (Roche 07961901001) with 8 cycles of PCR. After sample barcoding or transfer of DNA libraries from the Dept. of Molecular Pathology, 100-500 ng of library were captured by hybridization using the SureSelectXT Human All Exon V4 (Agilent catalog # 5190-4632) or xGen Exome Research Panel v2.0 (IDT) according to the manufacturer’s protocol. PCR amplification of the post-capture libraries was carried out for 12 cycles. Samples were run on a HiSeq 2000, HiSeq 2500, HiSeq 4000, or NovaSeq 6000 in a PE100 or PE125 run, using the HiSeq Rapid SBS Kit v2, HiSeq 3000/4000 SBS Kit, or NovaSeq 6000 SP/S1/S2/S4 Reagent Kit (200 or 300 Cycles) (Illumina).

Sequencing reads were aligned to the GRCh37 human reference genome, and variant calling was performed using the pipeline described previously (*54*). Variants across all genes were called if they had ≥ 8 independent reads, at least 3 independent variant calls, and a genotype quality (GQ) ≥ 20. Variant calls were annotated using ANNOVAR (*55*) for allele frequency in the gnomAD database (*56*). We restricted analysis to loss-of-function (LoF) protein-truncating variants (PTV), defined as strictly nonsense variants. Missense and synonymous variants, and other loss-of-function variants including start loss, canonical splice site variants, and frameshift variants were not considered. Filtering included a minor allele frequency ≤ 1E-3 in gnomAD v2.1.1 WES and CADD ≥ 20 (*56, 57*). Variants of interest that passed these filters were visually confirmed using in silico analysis outlined previously (*54*).

### Phenome-wide association analyses in the Mount Sinai Million cohort

To assess the cardiovascular and metabolic associations of the four genes encoding proteins localized to mitochondria, peroxisomes or lipid droplets (ECH1, GIMAP2, HADHA, VWA8) identified in patients with extreme BAT phenotypes, we analyzed whole-exome sequencing (WES) data linked to electronic health records (EHR) in the Mount Sinai Million Health Discoveries Program (MSM, https://icahn.mssm.edu/research/ipm/programs/mount-sinai-million). The deidentified Mount Sinai Million Health Discoveries Program data used in the study was accessed with approval from the Institutional Review Board at the Icahn School of Medicine at Mount Sinai (STUDY-20-00338). Genetic ancestries were inferred based on genetic similarity to reference populations from HapMap3 (*58*) using principal component analysis, yielding 19,856 African, 8,531 Admixed American, and 21,680 European MSM participants. Diagnoses were extracted from EHR based on ICD-9 and ICD-10 codes, which were then mapped to phecodes from the “Cardiovascular” and “Endocrine/Metabolic” categories based on phecodeX definitions (*59*). Fifteen quantitative measurements i.e., systolic and diastolic blood pressure, pulse pressure, mean arterial pressure, body mass index, weight, total cholesterol, LDL, HDL, non-HDL cholesterol, LDL/total cholesterol ratio, HDL/total cholesterol ratio, triglycerides, blood glucose and HbA1c were extracted from the EHR, and the median, minimum, and maximum values were calculated for each participant. Extreme outliers, (> ± 6 standard deviation from the trait mean), were excluded for each quantitative trait.

For each ancestry-specific cohort, a sparse genetic relationship matrix was constructed using 5,000 linkage disequilibrium (LD)-pruned random markers with a relatedness cut-off of 0.125. Null models for each phenotype were fitted using age, sex and first ten genetic principal components as covariates. WES variants were annotated using the Ensembl Variant Effect Predictor (VEP) v112 (*60*). Variants predicted to have “HIGH” impact were further annotated using LOFTEE (*56*) and only high confidence LoFs were retained as protein truncating variants (PTVs). Then rare PTVs with a POPMAX MAF less than 1% in gnomAD v4 exomes and genomes were selected (*61*). Cardiometabolic phenome-wide association studies (PheWAS) were performed using SAIGE (*62*) for binary phenotypes and inverse normalized quantitative traits with a cumulative minor allele count threshold of 10 for testing. Associations tested in all three cohorts were combined in a multi-ancestry meta-analysis using aggregated Cauchy association test (ACAT) and inverse variance weighting methods implemented in the metafor package (doi: 10.18637/jss.v036.i03). P values were adjusted using the Benjamini-Hochberg method. Only associations with a consistent direction of effect across all three cohorts were retained.

### Identification of *VWA8* pLOF variants in MGB Biobank

To identify individuals carrying predicted loss-of-function (pLOF) variants in *VWA8*, we queried whole-exome sequencing (WES) data from participants enrolled in the Mass General Brigham (MGB) Biobank, a hospital-based biorepository linking genomic data to longitudinal electronic health records (EHR). Analysis was conducted under MGB IRB protocol #2018P002674.

Variants within *VWA8* were annotated using Ensembl Variant Effect Predictor (VEP) and filtered for high-confidence pLOF variants—including stop-gain, frameshift, and essential splice-site alterations—as classified by LOFTEE (Loss-Of-Function Transcript Effect Estimator).

Following standard sample-level and variant-level quality control (excluding low-read-depth calls, poor genotype quality, and technical artifacts), carriers of qualifying *VWA8* pLOF alleles were identified and matched with de-identified clinical phenotypes, laboratory measurements, and ICD-10 diagnostic codes extracted from the MGB Research Patient Data Registry (RPDR) for downstream phenotypic characterization.

### Sequence conservation analysis and VWA8 structural annotation

Conservation analysis of human VWA8 was performed using the ConSurf server (https://consurf.tau.ac.il) (*63, 64*) using default parameters (comparison against 150 homologs, 40-94% sequence identical). Per-residue conservation groupings were mapped onto the AlphaFold model of VWA8 (UniProt A3KMH1). Conserved and variable protein regions were re-colored accordingly using PyMOL (version 3.1.6.1), with dark gray being the most conserved and dark blue being the most variable.

Amino acid sequences of VWA8 from human (UniProtKB: A3KMH1), chimpanzee (UniProtKB: H2Q7H4), mouse (UniProtKB: Q8CC88), rat (UniProtKB: A0A0G2K3W1), chicken (UniProtKB: A0A8V0XCZ9) and zebrafish (B0R0T1) were compared to identify the residue orthologous to human Gln87. The region surrounding Gln87 was aligned across species using SNAPGENE, permitting identification of the corresponding Gln86 residue in mouse Vwa8. Conserved and variable protein regions were re-colored accordingly with white being the most conserved and dark blue being the most variable.

### Animal studies

All animals in this study were on a C57BL/6J background and maintained on a 12-h light–dark cycle with free access to food and water. All mice were housed at 23 °C unless otherwise stated and fed with a standard rodent chow diet. Animal care and experimentation were performed according to procedures approved by the Institutional Animal Care and Use Committees at the Rockefeller University (protocol #24019-H).

### Generation of Vwa8 Q86X knock-in mice

To model the VWA8 Gln87Ter variant identified in our human BAT cohort, we generated mice harboring the orthologous premature termination codon in exon 3 of Vwa8 (Gln86Ter; Q86X) using CRISPR–Cas9-mediated genome editing at The Rockefeller University CRISPR and Genome Editing Resource Center and the Transgenic and Reproductive Technology Resource Center. We microinjected gRNA (TGCTGGACTATGGACTGAGC *TGG*) /Cas9 RNP complexes and a short single-stranded editing DNA template (GTTTACATTATTTGGGGATTTATATAGTTATATAGTAAAGTTATAATAGTTAAATTTACATTTCATTTTCTTTCTTTTTCCCAAAGTTTCAGACTCTCCAGCTtgaTCaATAGTCCAGCATCTGAGATGGCTGATGCAGAAGGATCTGCTGG) into B6J(Tac) mouse zygotes, which were subsequently transferred to the oviduct of surrogate female mice to carry to term. We genotyped 42 live-born pups, out of which 1 male mouse (heterozygous for the Q86X mutation) was selected as the founder. Successful editing was confirmed by Sanger sequencing. The founder mouse was bred to C57BL/6J wild type female mice. From there on, WT, heterozygous (Q86Xhet) and homozygous (Q86Xhom) mice were generated by breeding male Q86Xhet to female Q86Xhet. To genotype mice, we amplified the 902 base pair genomic region containing the edited sequence using the following primers: Forward (GCACATGCCTGCGTACATACACAT) and Reverse (ATGCATATGATGCAATACAACTGAGTGAG). The PCR product was then digested with BcII to uncover alleles with edited sequences. Given that our index patient was female, most of the metabolic phenotyping on Q86X mutant mice was performed in female mice.

### Generation of BAT-specific VWA8 KO

For the generation of the Adiponectin-Cre/Cas9 mice, we crossed the Adiponectin-Cre strain (JAX 028020) with homozygous Rosa26-floxed STOP-Cas9 knock-in mice (JAX 024857). Rosa26-floxed STOP-Cas9 knock-in mice have a Cre recombinase-dependent expression of Cas9. As a result, we obtained 50% Adiponectin Cre/Cas9 and 50% WT/Cas9. At 12–14 weeks of age, these mice underwent surgical exposure of interscapular BAT followed by direct injection of an adeno-associated virus (AAV2/8) (*39*) encoding a guide RNA targeting Vwa8 (GGTATCCACCGCGTCAACGC *TGG*). This gRNA was cloned into the 1179_pAAV-U6-BbsI-gRNA-CB-EmGFP plasmid (Addgene plasmid 89060) and AAVs were generated by Vector Biolabs. We injected 40 μl of AAVs per mouse (20 μl in one lobe of brown fat) at a concentration of 1 x 10^13^ GC/mL. Both Cre – and Cre + mice received the same guide targeting Vwa8. For injections, mice were anesthetized with inhalation of isoflurane, then a small incision was made over the interscapular area. After microinjections, the incision area was immediately closed and sutured. Buprenorphine extended release at a dose of 3.25 mg/kg was given postoperatively for pain control. The animals were put on a heating pad following the surgery until complete recovery and then were housed in pairs in clean cages. There was a minimum 3-week rest period between the surgery and the beginning of any experimental procedures.

Adiponectin Cre/Cas9 mice resulted in Vwa8 KO in BAT (BATVwa8KO), whereas WT/Cas9 were termed Cre (-) controls. Since most metabolic phenotyping in Q86X mutant mice was performed in female mice, all phenotyping in BATVwa8KO mice was done in male mice.

### In vivo BAT glucose uptake assay

BAT-specific glucose uptake was assessed as previously described (*65*). Vwa8 Q86X mutant female mice on a chow diet were acclimated to thermoneutrality (28°C) for 1 week prior to experiments. Male BAT Vwa8KO mice on a chow diet were at RT when assays were performed. On the day of the experiment 2-[3H]-deoxyglucose (Revvity, NET328A250UC) was orally gavaged in mice at a dose of 180 nCi per gram of body weight. 2-[3H]-deoxyglucose was administered in normal saline at a volume of 10 μl per gram of body weight without exogenous glucose or insulin. Mice were provided food ad libitum and were maintained in specific temperature-controlled chambers throughout. Thirty minutes after oral gavage, we measured blood glucose, sacrificed mice, collected ∼120 μl of whole blood in EDTA-containing vials and quickly dissected BAT. One snap-frozen BAT lobe from each mouse was weighed and homogenized in 400 μl of ice-cold H2O with phosphatase inhibitor added (PhosSTOP, Roche). A total of 400 μl of 0.15 M Ba(OH)2 and 400 μl of 0.15 M ZnSO4 were added to each homogenate to precipitate 2-[3H]-deoxyglucose-6-phosphate based on the Somogyi method.

Homogenates were centrifuged, the supernatant was discarded, and the pellet containing tissue 2-[3H]-deoxyglucose-6-phosphate was resuspended by adding 400 μl of SOLVABLE (Revvity, 6NE9100) and incubating at 60 °C for 30 min. After fully solubilizing the pellet, total homogenates were transferred to scintillation vials containing 15 ml of Ultima Gold liquid scintillation cocktail (Revvity, 6013321). In total, 10 μl of plasma was also added to 15 ml of Ultima Gold to record plasma tracer abundance in parallel. [3H] radioactivity was recorded using a liquid scintillation counter (Revvity, Tri-Carb 2910TR) and counts per minute were converted to disintegrations per minute according to counter efficiency. Data are reported as glucose uptake per whole BAT lobe.

### Cold tolerance testing and FLIR thermography

Cold tolerance was assessed by recording core-body temperatures of mice housed at 6 °C via rectal probe after acclimation to thermoneutrality (28°C) for at least 1 week. Rectal temperatures were recorded every 2 hours for the first 6 h of cold exposure, followed by daily measurements after this acute period. For both Q86X mutant and BATVwa8KO mice, rectal temperature was assessed in non-shaved mice to minimize the effects of hair loss on core body temperature. For BATVwa8KO mice specifically, hair had fully regrown in all mice 3 weeks after BAT exposure surgery.

For assessment of BAT-specific heat production, we used infrared thermography using a Teledyne FLIR E96 camera with emissivity set to 0.98. Mice were acclimated to thermoneutrality (28°C) at least 1 week prior to experiments. 3-4 days before housing in temperature-controlled chambers for cold exposure (6°C), mice were anesthetized under isoflurane at which point we shaved a 2 × 2-cm region in the midline interscapular and midline lumbar regions. We briefly applied Nair hair removal cream to the shaved regions to ensure lasting skin exposure. Mice were monitored during and after anesthesia and shaving to ensure full recovery and minimal irritation. Thermal images were captured by gently suspending non-anesthetized mice by the tail. Duplicate images for each mouse were analyzed using FLIR Thermal Studio software. We considered the average maximum temperature recorded in each shaved region as indicators of interscapular and lumbar temperature. The absolute temperature difference between interscapular and lumbar temperature was used to quantify BAT thermogenesis, as previously validated (*65*).

### Glucose tolerance test

Glucose tolerance was assessed in chow-fed BATVwa8KO and Cre (-) littermate control mice after a 6 h fast. Blood glucose levels were measured before and at the indicated time points after administration of glucose intraperitoneally at 1 g/kg. Following injection, blood glucose measurements were obtained using a glucometer.

### *Ex vivo* BAT respirometry

BAT O2 consumption rate was recorded using a Mitocell respirometer (MT200, Strathkelvin Instruments). Freshly isolated interscapular BAT was isolated from BATVwa8KO and Cre (-) control mice after 2 hours of cold exposure (6°C). Individual BAT lobes were minced and placed in sterile respiration buffer (2% BSA, 25 mM glucose and 100 μM sodium pyruvate in 1× DPBS), per the manufacturer’s instructions. Each BAT lobe was measured separately, with paired lobes serving as technical duplicate readings from one biological sample. Data are presented as the average O2 consumption rate per BAT lobe or as the average O2 consumption rate per BAT lobe mass.

### Tissue sectioning and histology

Freshly dissected BAT was placed in tissue cassettes (Fisher Scientific) and fixed in 10% neutral buffered formalin (Millipore Sigma) overnight at 4°C. The following morning, cassettes were washed three times in PBS before being stored in 70% ethanol. Paraffin embedding, sectioning and H&E staining were performed by the Memorial Sloan Kettering Cancer Center Laboratory of Comparative Pathology. H&E-stained sections were imaged using a wide-field fluorescence/ brightfield/DIC microscope (Zeiss) at the Rockefeller University Bioimaging Resource Center.

### Mitochondrial isolation from BAT

C57BL/6J WT mice (6–8 weeks old) were housed at 28 °C for 5 days before being single-housed at either 28°C or 4°C. Interscapular BAT was excised from seven mice, minced in 10 mL of MSH buffer (210 mM mannitol, 70 mM sucrose, 20 mM HEPES, pH 7.8, and 2 mg mL^-1^ fatty acid-free BSA), and homogenized on ice using a mechanical Potter–Elvehjem homogenizer (15 strokes). The homogenate was centrifuged at 8,500g for 10 minutes at 4°C, and the floating lipid layer was discarded. The resulting pellet was resuspended in MSH buffer and centrifuged at 600g for 5 minutes at 4°C to remove nuclei and cellular debris. The resulting post-nuclear supernatant was subsequently centrifuged at 8,500g for 10 minutes at 4°C to isolate the mitochondrial fraction. The mitochondrial pellet was resuspended in storage buffer (100 mM KCl and 20 mM K-TES, pH 7.2), and protein concentration was determined using the Pierce BCA Protein Assay Kit (Thermo Fisher Scientific, #23225).

### Protease protection assays

Mitochondria (400 μg) were incubated with trypsin (4 μg) in MSH buffer in a final volume of 200 μL. Samples were rotated end-over-end for 30 minutes at room temperature, and 25 μL of FBS was subsequently added to inhibit trypsin activity. Mitochondria were pelleted by centrifugation at 10,000g for 2 minutes at 4°C, and the supernatant was discarded. The mitochondrial pellets were washed twice with MSH buffer, with tubes rotated 180° between centrifugation steps to pellet the mitochondria on the opposite sides of the tube. Following the final wash, mitochondrial pellets were lysed in adipocyte lysis buffer (50 mM Tris, pH 7.5, 500 mM NaCl, 1% IGEPAL, 20% glycerol, and 2 mM EDTA), supplemented with Roche protease and phosphatase inhibitor cocktail tablets, to a final protein concentration of 5 μg μL^-1^. Lysates were stored at -80°C until subsequent analysis by Western blotting.

### Cellular studies in adipocytes

Primary mouse brown adipocytes were cultured and differentiated as described previously (*14, 27*). Experiments were conducted in differentiated brown adipocytes unless otherwise indicated. For assessment of *Vwa8* expression during differentiation, cells were collected on days 0–4 of differentiation.

### Vwa8 site directed mutagenesis

Mouse WT *Vwa8* (CCDS49550.1) was cloned into a custom lentivirus compatible vector (Genscript). Site directed mutagenesis was performed using the QuikChange II XL kit (Agilent). To generate the Q86X mutation, the primers utilized were: Forward (TGCTGGACTATGGACTAAGCTGGAGAGTCTGAAAT) and reverse (ATTTCAGACTCTCCAGCTTAGTCCATAGTCCAGCA). To generate silent mutations in amino acids R517, V518, and N519 of the Vwa8 constructs to avoid targeting by gRNA in rescue experiments, we utilized the following primers: Forward (CAGCCAGTGTGCCAGCATTTACTCGGTGGATACCATCCA) and reverse (ATGGTATCCACCGCGTAAATGCTGGCACACTGGC).

### CRISPR Cas9-mediated Vwa8 KO and rescue in brown preadipocytes

*Vwa8*-deficient mouse brown preadipocytes were generated using CRISPR–Cas9-mediated gene editing. A gRNA targeting *Vwa8* (GGTATCCACCGCGTCAACGC) was cloned in the lentiCRISPR-V2 (Addgene plasmid 52961) as previously described (*66*). The resulting plasmid was transfected into HEK293T cells along with packaging plasmids pMD2.G and psPAX2 to produce lentivirus. Mouse brown preadipocytes were transduced with lentivirus carrying lentiCRISPR-V2 with *Vwa8* gRNA and selected with puromycin. Cells were subsequently transduced with lentivirus carrying WT mouse Vwa8, mouse Vwa8 with the Q86X mutation, or an empty vector. WT and Q86X *Vwa8* sequences for rescue experiments were modified to generate silent mutations in amino acids R517, V518, and N519 to avoid targeting by gRNA. Protein expression of Vwa8 was assessed by immunoblotting with β-actin as a loading control.

### shRNA-mediated knockdown in primary brown adipocytes

shRNA sequences targeting *Vwa8* were obtained from the Broad Institute’s Genetic Perturbation Platform. Oligonucleotides 58 bp in length containing the targeting sequence CCTTGGCGAACACTTACTATT were cloned into the pLKO.1 vector from Addgene. The pLKO.1-TRC cloning vector was a gift from D. Root (Addgene plasmid 10878) (*67*). The pLKO.1-shRNAs, pMD2.G and psPAX2 three-package system were used to construct a silencing-expression lentivirus in HEK293T cells. Primary brown adipocytes were transduced with lentivirus on day 2 of differentiation, and puromycin selection was started at day 4 and lasted for 48-72 hours. Cells were used for experiments on day 8-10 of differentiation. Differentiated brown adipocytes were stimulated with norepinephrine (NE) at 10 μM or left unstimulated for assessment of thermogenic gene (6 hours) and protein expression (∼16 hours).

### Overexpression of Vwa8 isoforms in brown adipocytes

Mouse WT *Vwa8* long isoform (CCDS49550.1) and short isoform (CCDS88721.1) were cloned into a custom lentivirus compatible vector (Genscript). These constructs and an empty vector control were transfected along with packaging plasmids pMD2.G and psPAX2 for production of lentivirus in HEK293T cells. Lentivirus were harvested and concentrated with Lenti-X concentrator (Takara Bio). Primary brown adipocytes were transduced with lentivirus on day 2 of differentiation, and puromycin selection was started at day 4 and lasted for 48-72 hours. Cells were used for experiments on day 8-10 of differentiation.

### RNA isolation, cDNA synthesis and real-time PCR

For RNA extraction from cultured mature adipocytes, cells were lysed in RLT buffer (Qiagen) and RNA was extracted using RNeasy Mini kits (Qiagen). Total RNA was extracted from tissues using TRIzol and chloroform, and purified using an RNeasy Mini Kit (Qiagen). cDNA was synthesized through reverse transcription using a cDNA synthesis kit (Applied Biosciences). cDNA was analyzed by real-time PCR using specific gene primers and a SYBR Green Master Mix (Life Technologies). Relative fold changes of mRNA levels were calculated using the ΔCT method with cyclophilin B as reference gene. A list of primer sequences can be found in Table S7.

### Protein extraction and Western blotting

For protein extraction from cultured adipocytes and mouse tissues, cells and/or tissue were lysed in radioimmunoprecipitation assay buffer with protease inhibitor cocktail and phosphatase inhibitor cocktail. Protein extracts were resolved on pre-cast polyacrylamide gels (BioRad, 4–20% Mini PROTEAN) and transferred to a polyvinylidene fluoride membrane. Membranes were incubated overnight at 4°C with appropriate primary antibodies. Detection of proteins was carried out by incubation with horseradish peroxidase-conjugated secondary antibodies followed by enhanced chemiluminescence detection reagents. Band density was quantified using Fiji/ImageJ (National Institutes of Health (NIH). Primary antibodies for immunoblotting were: rabbit anti-Vwa8 (Proteintech, #31348-1-AP, 1:1000), rabbit anti-β actin (Cell Signaling, #4967 1:1,000), rabbit anti-vinculin (Cell Signaling, #4650, 1:1000), rabbit anti-Hk2 (Cell Signaling, #2867, 1:1000), rabbit anti-Glut4 (Abcam, #ab33780, 1:1000), rabbit anti-cyclophilin B (Abcam, ab16045, 1:1000), rabbit anti-Ucp1 (Abcam, #ab209483, 1:1000), rabbit anti-Tomm20 (Abcam, #ab56783, 1:1000), rabbit anti-Atp5a1 (Abcam, #ab176569, 1:1000), mouse anti-total OXPHOS (Abcam, #ab110413, 1:1000), rabbit anti-DYKDDDDK (CST, #14793, 1:1000), rabbit anti-Arp2 (CST, #5614, 1:1000).

### Plate-based cellular respirometry

Respirometry on mature brown adipocytes was performed in 96-well plates per the manufacturer’s instructions (Seahorse, Agilent). Brown preadipocytes were plated in 96-well seahorse plates, transduced with virus, selected, and assays were done with the indicated compounds on day 8-10 of differentiation.

### Immunofluorescence confocal microscopy

Primary brown adipocytes were grown on collagen-coated 8-well chamber slides with #1.5H glass bottoms (Ibidi #80807). Cells were transduced with lentivirus encoding FLAG-tagged VWA8 long isoform or empty vector. On day 7 of differentiation, cells were fixed in 4% paraformaldehyde for 15 minutes and washed with PBS. Following permeabilization with 0.1% Triton X-100 in PBS for 10 minutes, cells were incubated with primary antibodies DYKDDDDK rabbit mAb (D6W5B, CST); ATP5A1 mouse mAb (15H4C4, Invitrogen) at a 1:200 dilution in blocking buffer (1% BSA + 1% donkey serum in PBS) for 1 hour at room temperature. The cells were subsequently washed in PBS before staining with the corresponding secondary antibodies (anti-Rb AF568, anti-Ms AF647) at a 1:400 dilution for 45 minutes. Nuclei were counterstained with 1μg/mL DAPI for 15 minutes and lipid droplets were stained with HCS LipidTOX Green neutral lipid stain (Invitrogen, H34476) diluted 1:200 in warm PBS for 30 minutes. Cells were imaged in PBS on a Zeiss LSM 980 inverted confocal microscope equipped with an Airyscan detector and a Plan-Achromat 63x/1.4 NA oil-immersion objective. Raw images underwent Airyscan processing in ZEN. Images were then adjusted in Fiji (ImageJ) for visualization.

### Quantitative proteomics of Vwa8-deficient brown adipocytes and pathway enrichment analysis

Primary brown adipocytes transduced with control or Vwa8-targeting shRNA were collected under basal conditions or following NE stimulation for 16 hours, resulting in four experimental groups, with 4 biological replicates each. Cells were lysed with NP-40 based lysis buffer (Tris HCl 20mM, KCl 100mM, NP-40 0.5%) supplemented with protease inhibitor cocktail and phosphatase inhibitor cocktail. For liquid chromatography–mass spectrometry (LC-MS), 20ug of protein were extracted per sample, and samples were reduced and alkylated before overnight acetone precipitation. Pellets were spun down and dried, then resuspended to undergo Trypsin and Lys-C digestions. Digestion reactions were stopped with neat TFA. Samples then underwent solid phase extraction to remove impurities, prior to being analyzed by LC-MS (120 min analytical gradient and separated using a 25cm EASY Sprayer column (C18 reversed phase)) in DIA (Data independent acquisition) mode. The mass spectrometer (Ascend) was operated in high res./high mass accuracy mode.

Raw data files were analyzed by Spectronaut v.19, where the data were searched as Direct-DIA (DIA files analyzed directly without the assist of a library), queued against the mouse database. Further analysis was performed using Perseus. Protein quantity values were log2 transformed and contaminants were removed from analysis. Data were also filtered to keep proteins that had more than 2 stripped sequences identified and produced valid values for 3 out of 4 replicates in at least one group. Missing values were imputed with random low-abundant signals. Principal component analysis (PCA) was performed to assess differences in global protein abundance profiles across the four experimental groups. Differential protein abundance was assessed using one-way analysis of variance followed by Tukey-adjusted pairwise comparisons. Comparisons of Vwa8 knockdown versus control were performed separately under basal and NE-stimulated conditions. Proteins with adjusted P < 0.01 and absolute log2 fold change > 0.5 were considered differentially abundant.

Differentially abundant proteins (up and down regulated) identified in Vwa8 knockdown cells relative to controls, under basal and NE-stimulated conditions, were evaluated with pathway enrichment analysis using Ingenuity Pathway Analysis (IPA, QIAGEN).

### Vwa8 affinity purification coupled to mass spectrometry

Brown adipocytes expressing 3X FLAG-tagged Vwa8 long or short isoforms, or empty vector, were processed for affinity purification of Vwa8-associated proteins. Cells were lysed in NP-40 based lysis buffer (Tris HCl 20mM, KCl 100mM, NP-40 0.5%) supplemented with protease inhibitor cocktail and phosphatase inhibitor cocktail. Then, 1 mg of protein from the lysates was incubated with 30 μl of anti-FLAG M2 magnetic beads (Sigma) overnight at 4 °C. Beads with purified proteins were washed three times with 1 ml of ice-cold lysis buffer followed by three 1 ml TBS washes. Proteins were eluted by competition with 50 ul of 3× FLAG peptide at 100 ng/ul. Empty-vector samples were processed in parallel to identify nonspecific protein recovery.

Eluates were subjected to reduction and alkylation, followed by chloroform/methanol/water extraction to remove lipids and other impurities. Proteins were digested overnight with trypsin and Lys-C, and the resulting peptides were purified by solid-phase extraction. Peptides were separated by reversed-phase liquid chromatography using a 12-cm C18 pulled-emitter column with a 70-min analytical gradient and analyzed on an Orbitrap Ascend mass spectrometer operated in high-resolution, high-mass-accuracy mode. Protein identification and quantification were performed using Proteome Discoverer (version 3.3; Thermo Fisher Scientific) and Mascot (Matrix Science). Mass spectrometry data were searched against a mouse protein sequence database supplemented with custom protein sequences and sequences corresponding to trypsin and Lys-C.

Affinity purification–mass spectrometry (AP-MS) was performed on three biological replicates of brown adipocytes expressing FLAG-tagged VWA8-long, VWA8-short, or an empty-vector (EV) control. Protein intensity data obtained using Proteome Discoverer were imported into Perseus for downstream analysis. Protein intensities were log₂-transformed, and proteins annotated as contaminants were removed. The dataset was subsequently filtered to retain proteins detected in at least two of three biological replicates in at least one experimental group. Missing protein intensity values were imputed before principal component analysis (PCA) and statistical testing. Pairwise comparisons between experimental groups were performed using two-sample t tests. Given differences in the abundance of the two VWA8 isoforms in affinity-purified samples, downstream analyses of VWA8-associated proteins focused on comparisons of each isoform with the EV control.

Proteins with a positive log₂ fold change and a q value < 0.05 relative to the EV control were considered significantly enriched in the corresponding VWA8 affinity purification. To increase confidence in the identification of VWA8-associated proteins, we further restricted our analysis to proteins identified by at least two unique peptides and detected in at least two of three biological replicates of the corresponding VWA8 affinity purification before imputation. To minimize the contribution of nonspecific protein recovery, proteins were cross-referenced against the Contaminant Repository for Affinity Purification (CRAPome). Proteins detected in ≥20% of the 343 human negative-control AP-MS experiments included in the reference dataset were excluded from the candidate protein lists. Proteins without a corresponding entry in the CRAPome dataset were retained if they met the remaining filtering criteria.

Volcano plots were generated using log₂ fold changes and −log₁₀-transformed nominal P values, with statistical significance determined by q values. Pathway enrichment analyses were performed independently on the sets of candidate VWA8-long- and VWA8-short-associated proteins using Ingenuity Pathway Analysis (IPA; QIAGEN). To visualize the recovery of proteins associated with actin cytoskeletal organization, proteins assigned to the Actin Disassembly Signaling Pathway were selected for heatmap representation. Mean z-scores were calculated for each experimental group using the processed, imputed intensity dataset and visualized using a common color scale across proteins and experimental conditions.

### Transmission electron microscopy in brown adipose tissue

BAT was dissected from 10-week-old female Q86X mutant mice and controls housed at RT. Samples were fixed in 2% glutaraldehyde and 4% PFA in 0.1 M sodium cacodylate buffer (pH 7.2) at room temperature for more than an hour, postfixed in 1% osmium tetroxide, dehydrated through an acetone series, and processed for embedding in Eponate 12 (Ted Pella, Inc.).

Ultrathin sections (65 nm) were cut, post-stained with uranyl acetate and lead citrate and imaged on a Tecnai 12 electron microscope (FEI, Hillsboro, OR) at 120 kv, equipped with an AMT BioSprint29 digital camera (Danvers, MA). Images were acquired from randomly selected areas in the sections while the operator remained blinded to sample identity.

TEM images taken at 1,900× (4.79 nm/pixel) were analyzed with a custom Python pipeline. Mitochondria were segmented with the pretrained MitoNet model (MitoNet_v1, empanada-napari v1.2.4; Conrad & Narayan, 2023). We used the default inference settings and removed objects smaller than 0.05 µm². Lipid droplets were segmented with Cellpose-SAM (Cellpose v4.2.1). Cellpose detects round organelles in general, so each object was kept as a lipid droplet only if its interior texture was low as measured by the standard deviation of a difference-of-Gaussians filtered image within the object, its mean intensity was no more than 35 gray levels above the image median, its area was ≥ 0.3 µm², and no more than 30% of it overlapped MitoNet-segmented mitochondria. The thresholds were set by visually inspecting segmentation overlays on a subset of images. Objects were measured with scikit-image (v0.26.0). For each image we recorded the fraction of image area covered by each class. Per-image values were averaged within each sample. 9 images were obtained per mouse, and 3 mice per genotype were quantified.

---

**Fig. S1.**
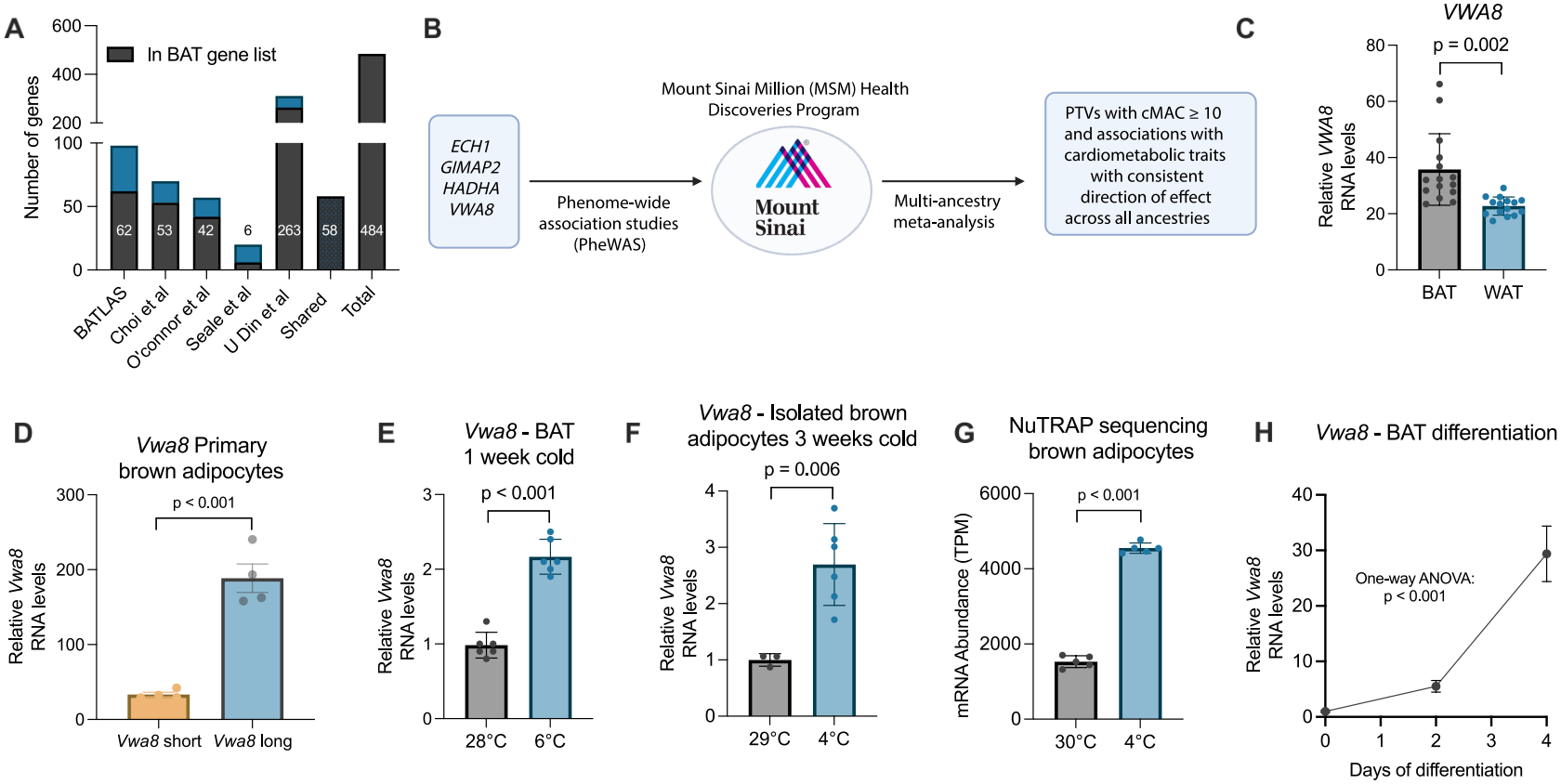
Genetic discovery pipeline and regulation of VWA8 expression in brown adipocytes. (A) Number of genes contributed by each source to the curated list of 484 distinct brown adipose tissue (BAT) genes. Black bars show the number of genes unique to each source list and blue bars show the number of genes also present in at least one other list. (B) Schematic of the phenome-wide association study (PheWAS) and multi-ancestry meta-analysis conducted in the Mount Sinai Million Health Discoveries Program. (C) Relative VWA8 RNA abundance in 15 paired human BAT and WAT samples from a previously published transcriptomic dataset (*31*). (D) qPCR for the long and short isoforms of Vwa8 in differentiated primary mouse brown adipocytes (n=4). (E) qPCR for Vwa8 in BAT from mice housed at 28°C or exposed to 6°C for 1 week (n=6 per condition). (F) Relative Vwa8 RNA abundance in mature brown adipocytes isolated from mice housed at 29°C (n=3) or acclimated to 4°C for 3 weeks (n=6) from a previously published RNA sequencing dataset (*36*). (G) Nuclear tagging and translating ribosome affinity purification (NuTRAP) sequencing in BAT from mice housed at 4°C or 30°C for 1 week. Normalized transcript abundance is expressed as transcripts per million (TPM) (n=5 per condition) (*37*). (H) qPCR of Vwa8 mRNA expression during in vitro differentiation of brown adipocytes (n=6 per time point). Group summaries show means ± SEM. Statistical significance was calculated using paired Student’s t test in (C), one-way analysis of variance (ANOVA) in (H), and unpaired Student’s t test [(D to G)].

**Fig. S2.**
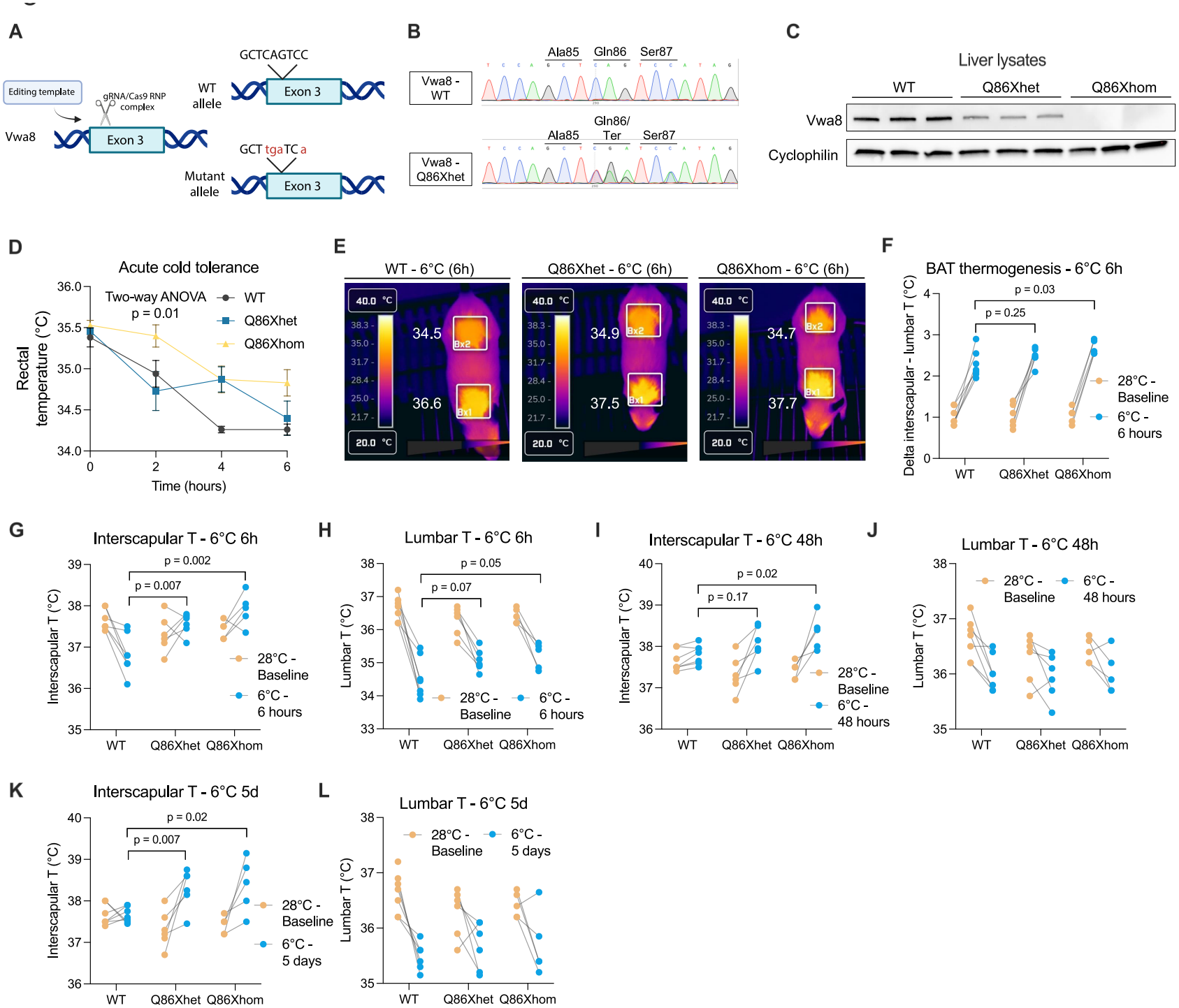
**Generation and characterization of Vwa8 Gln86Ter knock-in mice. (**A) Schematic of the CRISPR-Cas9 gene editing strategy used to introduce the Gln86Ter (Q86X) variant in exon 3 of mouse Vwa8. (B) Sanger sequencing chromatograms of the targeted region in a WT mouse and the heterozygous founder. (C) Western blot for VWA8 and cyclophilin in liver lysates from WT, Q86Xhet, and Q86Xhom mice. (D) Rectal temperature during 6 hours of cold exposure (6°C) (WT n=5, Q86Xhet and hom n=7). (E) Representative thermal images of WT, Q86Xhet, and Q86Xhom mice after 6 hours at 6°C. (F) BAT thermogenesis at baseline (28°C) and after 6 hours at 6°C. (WT n=7, Q86Xhet n=6 and Q86Xhom n=5). (G to L) Interscapular (G, I and K) and lumbar (H, J and L) surface temperatures at baseline (28°C) and after 6 hours (G and H), 48 hours (I and J), and 5 days (K and L) at 6°C. (WT n=7, Q86Xhet n=6 and Q86Xhom n=5). Connected data points represent measurements from the same animal. Group summaries show means ± SEM. Statistical significance was calculated using two-way analysis of variance (ANOVA) (D) and unpaired Student’s t-test (F to L).

**Fig. S3.**
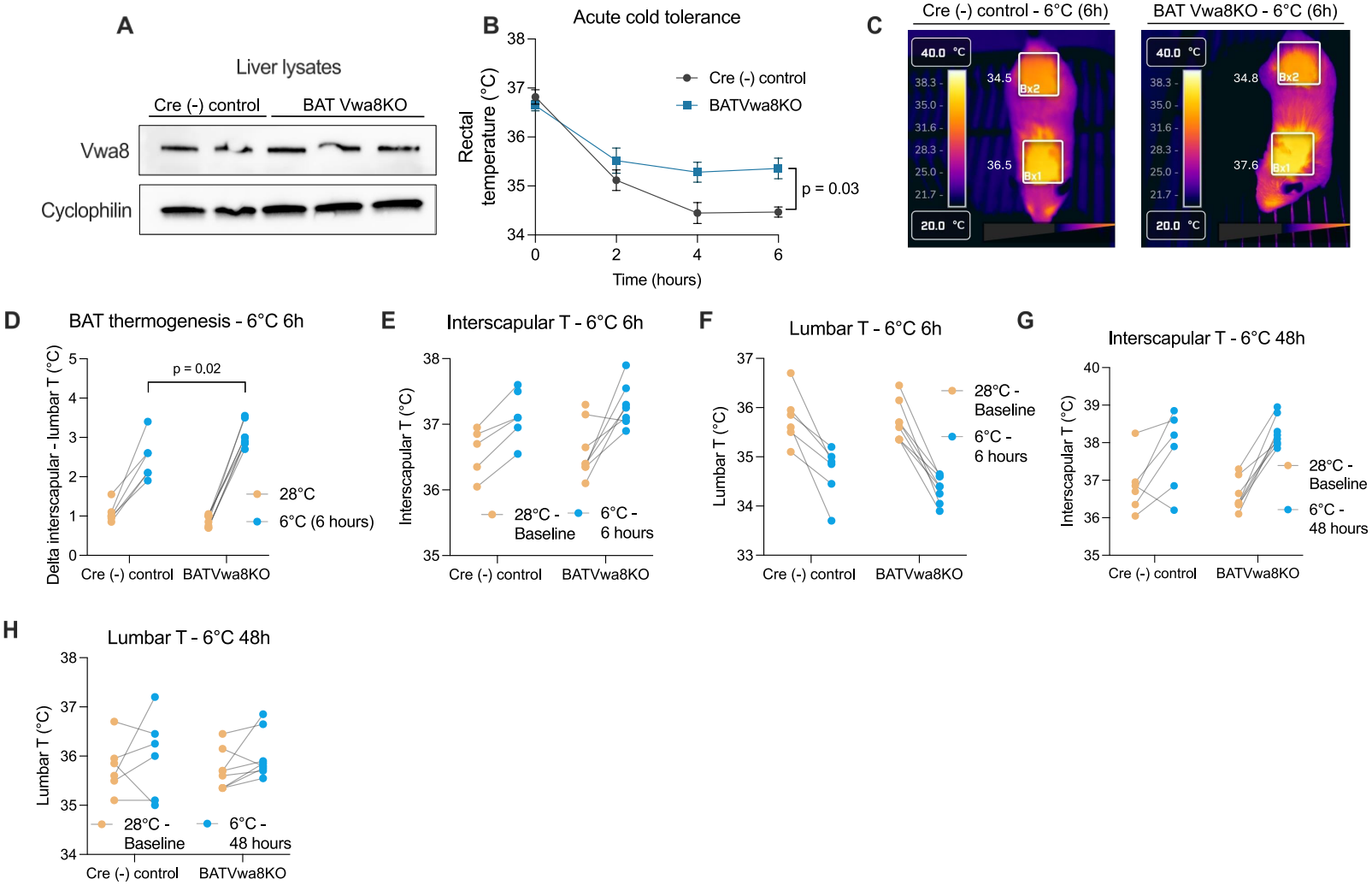
Additional characterization of BAT-specific Vwa8 knockout mice. (A) Western blot for Vwa8 and cyclophilin in liver lysates from Cre (-) control and BAT Vwa8KO mice. (B) Rectal temperature of control (n=6) and BAT Vwa8KO (n=5) mice during 6 hours of cold exposure (6°C). (C) Representative thermal images of control and BAT Vwa8KO mice after 6 hours at 6°C. (D) BAT thermogenesis at baseline (28°C) and after 6 hours at 6°C (Cre - control n=6, BAT Vwa8KO (n=8). (E to H) Interscapular (E and G) and lumbar (F and H) surface temperatures at baseline and after 6 hours (E and F) or 48 hours (G and H) at 6 °C (Cre - control n=6, BAT Vwa8KO (n=8). Individual data points represent data from a single animal. Connected data points represent measurements from the same animal. Group summaries show means ± SEM where applicable. Statistical significance was calculated using two-way analysis of variance (ANOVA) (B) and unpaired Student’s t-test (D).

**Fig. S4.**
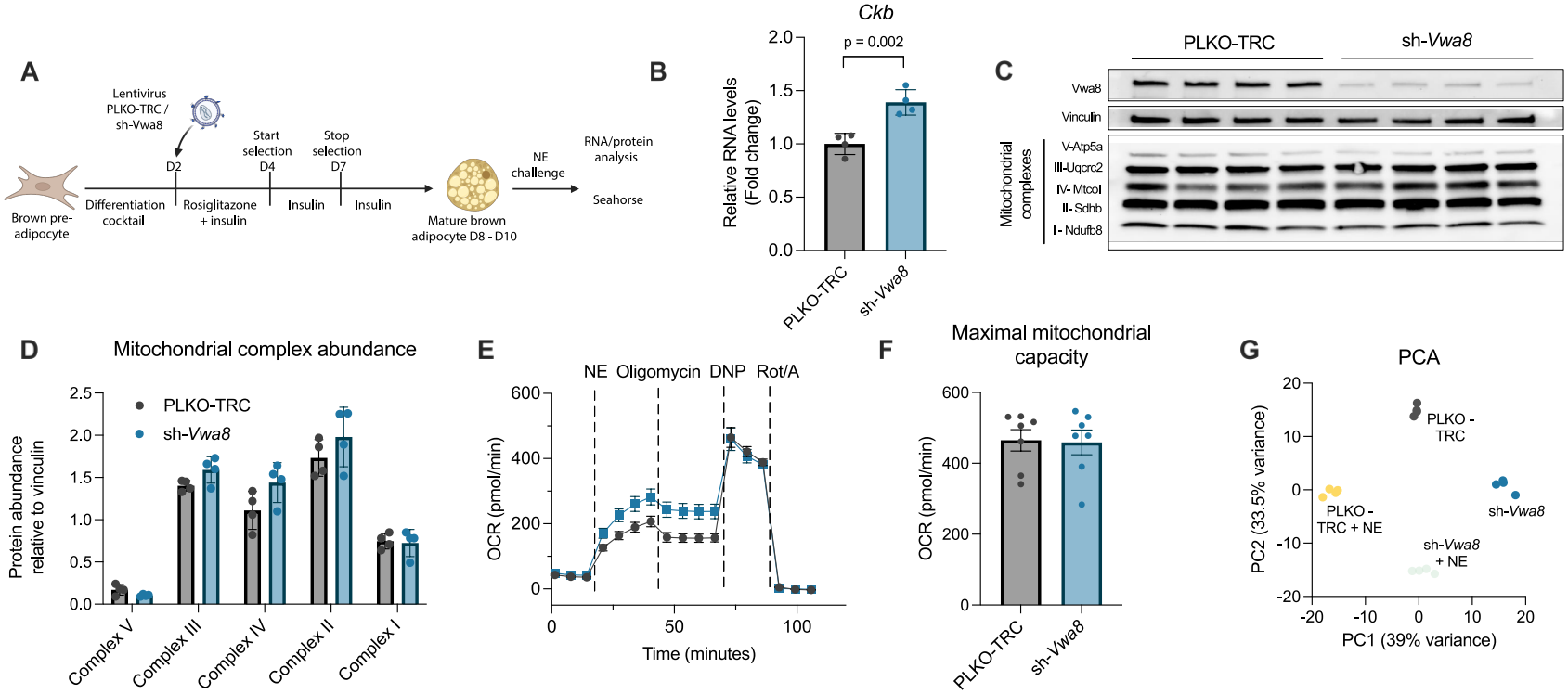
Vwa8 knockdown remodels the brown adipocyte proteome without detectable changes in mitochondrial respiratory capacity. (A) Schematic of shRNA-mediated Vwa8 knockdown in mouse primary adipocytes and experiments performed in these cells. (B) qPCR for Ckb in control and Vwa8 KD brown adipocytes. (C and D) Representative Western blot for Vwa8, representative subunits of mitochondrial oxidative phosphorylation (OXPHOS) complexes, and vinculin (C) and their quantification relative to vinculin in control (pLKO-TRC) and Vwa8 KD (sh-Vwa8) brown adipocytes (D) (n=4 per genotype). (E and F) OCR in control and Vwa8 KD brown adipocytes upon sequential addition of NE, oligomycin, 2,4-dinitrophenol (DNP), and rotenone plus antimycin A (Rot/A) (E) and quantification of maximal mitochondrial respiratory capacity (F). (n=7 per genotype). (G) Principal component analysis (PCA) of quantitative proteomic profiles from control and Vwa8 KD brown adipocytes under basal conditions or after NE stimulation. (n=4 biological replicates per group). The axes indicate the variance explained by each component. Group summaries in (B), (D), and (F) show means ± SEM. For (B) unpaired Student’s t-test was performed.

**Fig. S5.**
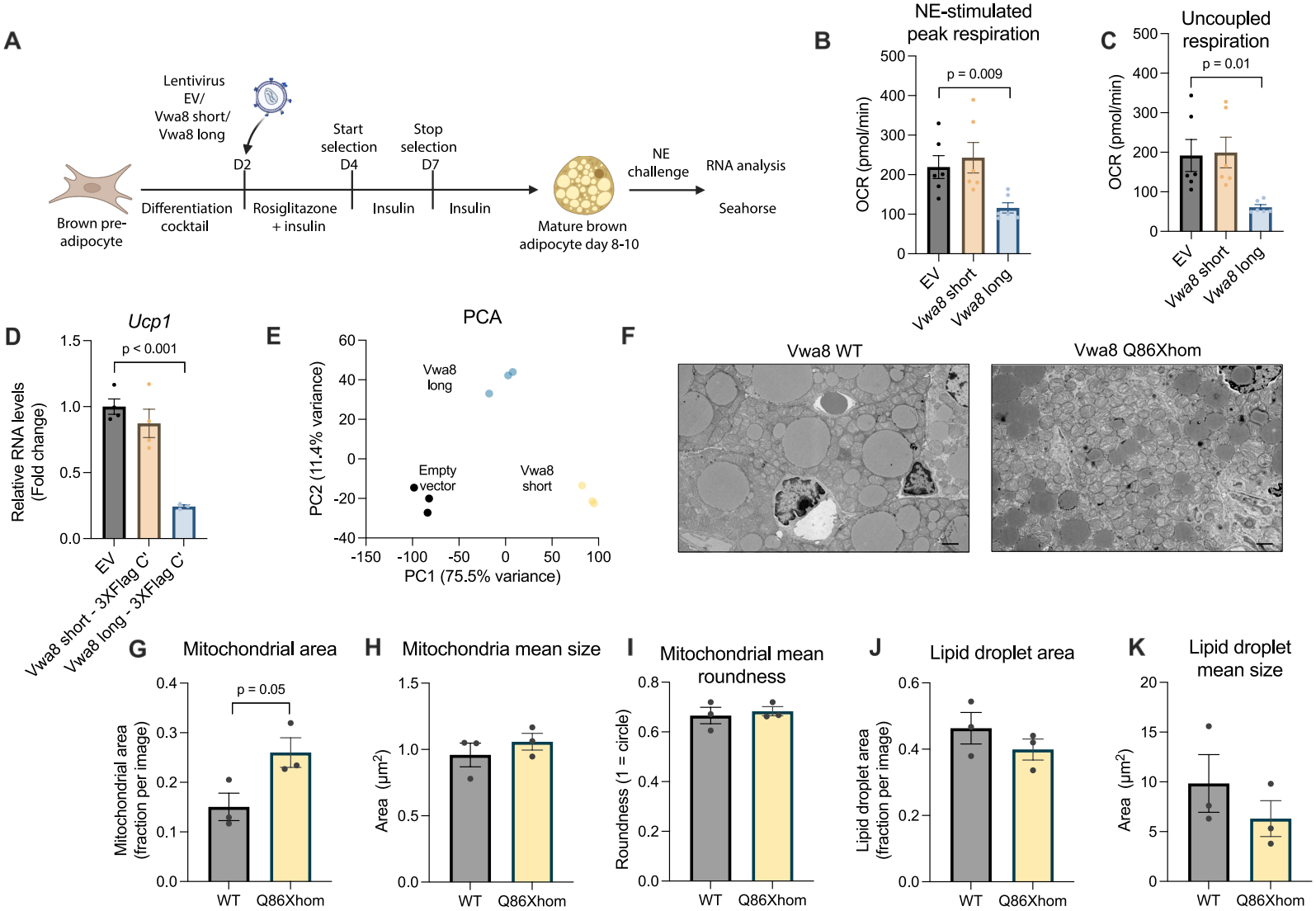
Vwa8 isoform overexpression in brown adipocytes and ultrastructural characterization of Vwa8 Q86X knock-in BAT. (A) Schematic of the experimental strategy for lentivirus-mediated overexpression of Vwa8 isoforms in primary brown adipocytes. (B and C) Quantification of peak NE-stimulated oxygen consumption rate (OCR) (B) and mean OCR after oligomycin (C) in brown adipocytes transduced with empty vector (EV), short Vwa8, or long Vwa8. (D) qPCR for Ucp1 in brown adipocytes expressing the short or long isoforms of VWA8 with a C-terminal 3×FLAG tag or an EV. (E) Principal component analysis (PCA) of affinity purification–mass spectrometry (AP-MS) data from brown adipocytes expressing FLAG-tagged Vwa8-long, Vwa8-short, or an EV (n = 3 biological replicates per group). (F) Representative transmission electron microscopy images of BAT from female wild-type (WT) and homozygous Vwa8 Gln86Ter (Q86Xhom) mice housed at room temperature. Scale bars, 2μm. (G to K) Quantification of the (G) mitochondrial area, (H) mitochondria mean size, (I) mitochondria roundness, (J) lipid droplet area, and (K) lipid droplet size (n=3 mice per genotype, mean of 9 images per mouse). Points in (B) to (D) represent biological replicates. Bars show means ± SEM where applicable. Statistical significance was calculated using unpaired Student’s t-test [(B), (C), (D), and (G)].

**Table S1.** Curated list of genes enriched in brown adipose tissue.

| Source | Genes in each list |
|---|---|
| Perdikari et al. *(26)* | *UCP1*, *POLN*, *PCK1*, *CPT1B*, *KCNK3*, *LETMD1*, *EHHADH*, *ACADVL*, *DES*, *ADCY3*, *ACADS*, *AKAP1*, *ECH1*, *PPARGC1B*, *PANK1*, *ECHS1*, *ACO2*, *IDH3A*, *HADHA*, *ACAT1*, *CRLS1*, *BCKDHB*, *OGDH*, *AGPAT3*, *NDUFAB1*, *UQCR10*, *PDHA1*, *ETFA*, *COQ6*, *SLC25A39*, *IMMT*, *NDUFB9*, *DLD*, *HCCS*, *DNAJA3*, *SGPL1*, *AMACR*, *SOD2*, *UQCRC1*, *CHCHD3*, *SUCLG1*, *SDHC*, *MRPL34*, *ECSIT*, *NDUFS1*, *NDUFS3*, *NDUFS8*, *NDUFB2*, *MRPL15*, *GOT1*, *COX5A*, *DLST*, *OXNAD1*, *POLDIP2*, *ACSL5*, *PPIF*, *TIMM50*, *NDUFB7*, *PHB2*, *HSPA9*, *MARCH5*, *IDH3B*, *TBRG4*, *SDHA*, *CIAPIN1*, *COX7A2*, *MRPS7*, *CYC1*, *COX10*, *HSPD1*, *NDUFV1*, *SLC25A11*, *PTCD3*, *AURKAIP1*, *SDC4*, *TIMM44*, *MRPS5*, *MRPS22*, *C1QBP*, *MTIF2*, *NDUFS2*, *DNAJC11*, *UQCRB*, *NDUFA13*, *GLRX5*, *THEM4*, *MRPS18B*, *ACSF2*, *MT-ND3*, *MT-CO3*, *GK*, *MT-ND2*, *BSG*, *VWA8*, *UQCC1*, *GATB*, *NDUFAF5*, *FLAD1* |
| Choi et al. *(27)* | *ACOT11*, *OTOP1*, *ACACA*, *ADRB3*, *AQP7*, *EBF2*, *CIDEA*, *SLC36A2*, *NRG4*, *LEP*, *GPR81*, *IRS3*, *CPN2*, *MYL2*, *CELA3B*, *CPA1*, *REG1*, *MYBPC1*, *ART3*, *LRRC39*, *DMRT2*, *TPM3*, *COX8B*, *TRY5*, *MYBPC2*, *CELA2A*, *CTRB1*, *PNLIP*, *CPB1*, *ACTN3*, *TTN*, *GPD1*, *APOBEC2*, *CTRL*, *MYH7*, *SLC2A4*, *TNNT1*, *TNNI1*, *PRSS2*, *TPM2*, *TXLNB*, *CIB2*, *KLB*, *LGALS12*, *TUSC5*, *SMTNL1*, *DYSFIP1*, *PROCA1*, *ELOVL3*, *DHRS7C*, *TSPAN18*, *GYS2*, *CYP1A1*, *PNLIPRP2*, *SGCG*, *UCP3*, *PRSS1*, *REG2*, *STAC3*, *ABRA*, *PNLDC1*, *NRAC*, *FCOR*, *PLET1OS*, *SOX6OS*, *CTCFLOS*, *PARAL1*, *UCP1*, *POLN*, *PCK1* |
| O’connor et al. *(29)* | *MYH4*, *UCP1*, *AMPD1*, *MYH7*, *ZIC1*, *CPN2*, *ATP2A1*, *CKMT2*, *CACNA1S*, *ELOVL3*, *MAB21L2*, *TMEM233*, *MYL2*, *OTOP1*, *LNCBATE10*, *KLHL40*, *TNNT3*, *MYLK4*, *CIDEA*, *TTN*, *LRRC30*, *MYOZ1*, *TNNI1*, *PVALB*, *MYL3*, *TCAP*, *LGR6*, *FABP3*, *FBXO40*, *SMTNL1*, *VGLL2*, *OBSCN*, *TNNI2*, *MYPN*, *ACTN2*, *NCTC1*, *MLIP*, *ARPP21*, *DIO2*, *PPP1R27*, *KLHL41*, *MYOZ3*, *MYH2*, *ART1*, *COX8B*, *SCN4A*, *FABP3-PS1*, *MYH1*, *COX7A1*, *EEF1A2*, *CPT1B*, *LMOD3*, *MYLPF*, *NMRK2*, *MB*, *ANKRD2*, *LINGO3* |
| Seale et al. *(30)* | *OTOP1*, *CPT1B*, *CIDEA*, *UCP1*, *COX7A1*, *COX8B*, *NTRK3*, *CPN2*, *DIO2*, *ELOV16*, *S100B*, *GPD2*, *PPARGC1A*, *ESRRG*, *EVA1*, *ELOVL3*, *ACAA2*, *PPAR-A*, *ACSS1*, *PRDM16* |
| Din et al. *(31)* | *TMEM88*, *UQCRFS1*, *ACSL5*, *SIRT5*, *MARC2*, *ST6GALNAC4*, *OXSM*, *PTCD3*, *AIFM1*, *ENOX1*, *PCDH17*, *EBF2*, *ZNF334*, *DNAJA3*, *SDK2*, *PGBD5*, *WNT5A*, *TMEM116*, *DDX11*, *SLITRK6*, *PDE10A*, *GPD2*, *NLGN4X*, *L2HGDH*, *ALPK3*, *TFB1M*, *CLUH*, *MCCC1*, *COQ2*, *SLC25A22*, *EPT1*, *HSPA9*, *TMC5*, *AK2*, *SGPL1*, *HHIPL2*, *GINS3*, *C12ORF73*, *PTGES2*, *PPARGC1B*, *ACSS1*, *MRPS25*, *PPARA*, *TFPI2*, *PPARGC1A*, *DPP10*, *EGLN3*, *SCEL*, *TIMM8B*, *VWA8*, *SORL1*, *UCP2*, *ATPAF1*, *FAM162A*, *NMNAT1*, *MSRB1*, *FBXO5*, *C8ORF4*, *NDUFAF4*, *ACE2*, *COX7C*, *PAM16*, *FAM96A*, *NDUFB9*, *COX5A*, *C11ORF1*, *HAVCR2*, *AGBL4*, *RNFT2*, *SLC39A8*, *ADCY3*, *LRP1B*, *PPM1K*, *TUBA4A*, *COX17*, *NDRG4*, *NDUFB5*, *HLA-DMA*, *NDUFB1*, *SQLE*, *PRKCA*, *FAM210A*, *AGPAT9*, *RNF157*, *ZNF681*, *PDK1*, *CYCS*, *HOXA3*, *CYP11A1*, *COQ3*, *PDHX*, *DLAT*, *LURAP1*, *PANK1*, *ZNF385B*, *TGM2*, *C9ORF24*, *GIMAP2*, *GLYCTK*, *GPD1L*, *SORCS1*, *ADCK3*, *SLC2A6*, *CS*, *SDHD*, *RDH13*, *MRPS22*, *COQ9*, *AK5*, *SLC4A4*, *SLC14A1*, *PCSK2*, *CECR2*, *FAM151A*, *ACAD10*, *ANK3*, *ACOT2*, *BAG1*, *NRXN1*, *MROH7*, *CATSPER2*, *IDH3A*, *RPS27A*, *PRDM16*, *C22ORF15*, *MSI2*, *LHX8*, *ATP1B3*, *TPI1P2*, *NTRK3*, *HADHB*, *SFXN4*, *CLYBL*, *LMO3*, *GPM6B*, *HADH*, *SNHG15*, *HOXA2*, *SLC22A3*, *CHAC2*, *HYAL1*, *PPTC7*, *HR*, *SMOC1*, *LRRC52*, *MAP3K15*, *CIDEA*, *SLC2A1*, *CMC2*, *MRPL13*, *KCNK3*, *GNG7*, *SLC27A2*, *DDT*, *AUH*, *HGD*, *CPA1*, *ERBB3*, *BPHL*, *HADHA*, *LRPPRC*, *MRPS18B*, *C5ORF63*, *BDH1*, *PITPNM1*, *LPIN1*, *ADAMTSL2*, *PLIN5*, *EYA1*, *HDDC2*, *LOC100506060*, *C9ORF123*, *CRLS1*, *CYFIP2*, *COQ6*, *COL11A2*, *POLN*, *AKR1CL1*, *HBEGF*, *SDC4*, *PLA1A*, *ATP5F1*, *CPT2*, *CD83*, *CTH*, *MAD2L1*, *CRHBP*, *DLD*, *GPT*, *PDHB*, *GK3P*, *IMMT*, *ICAM3*, *RAB3A*, *CHCHD10*, *ATP5L*, *NDUFB8*, *SGK2*, *TIMM10*, *L1CAM*, *KCTD1*, *F8*, *SLC4A3*, *BCKDHB*, *CKB*, *RBP1*, *TBX5*, *PCK1*, *BEX1*, *C1QBP*, *TFRC*, *CYSLTR2*, *GCKR*, *FUT3*, *NDUFA6*, *DIO2*, *AKAP1*, *EPSTI1*, *FANCE*, *MUT*, *PIP5K1B*, *OTC*, *OAS2*, *ST8SIA4*, *CIB2*, *TMEM97*, *GOT1*, *ATP1A1*, *COBL*, *MAP3K5*, *COX10*, *GK*, *SERHL2*, *DNAJC27*, *RYR2*, *UQCRB*, *BLM*, *DDTL*, *LOC100287042*, *OTOF*, *VDAC2*, *HSPD1*, *PHB2*, *ACADSB*, *OXNAD1*, *STAT4*, *EMB*, *SLC2A4*, *DHRS4L2*, *NDUFA8*, *SLC16A7*, *AURKA*, *IRF7*, *SLC25A42*, *CDH19*, *C4B*, *PDE4D*, *PPIP5K1*, *SCN7A*, *ATP1A1OS*, *APOO*, *COX7B*, *USMG5*, *UQCRH*, *CISD1*, *SAA4*, *SPINK2*, *MRPL15*, *IDO1*, *RORB*, *SLC27A6*, *ANGPTL7*, *TOB1*, *FABP3*, *IDI2-AS1*, *MRPL46*, *MT2A*, *RTP4*, *UCP1*, *RPL22L1*, *TTC36*, *MT1E*, *BOLA3*, *NR6A1*, *NDUFA1*, *HSD17B10*, *GCH1*, *GNAT3*, *COL28A1*, *HIST2H2BA*, *HMGB3*, *UQCRBP1*, *PDZD9*, *HOXA4*, *CPN2*, *OPA1-AS1*, *ASPG*, *CENPV*, *UQCRHL*, *FAM86JP*, *PCBD1*, *HOXA7*, *HOXA5*, *ACOT6*, *MT1L*, *ZNF728*, *HCN2*, *CKS2*, *RAMP1*, *MT1A*, *MOGAT1* |

**Table S2.**
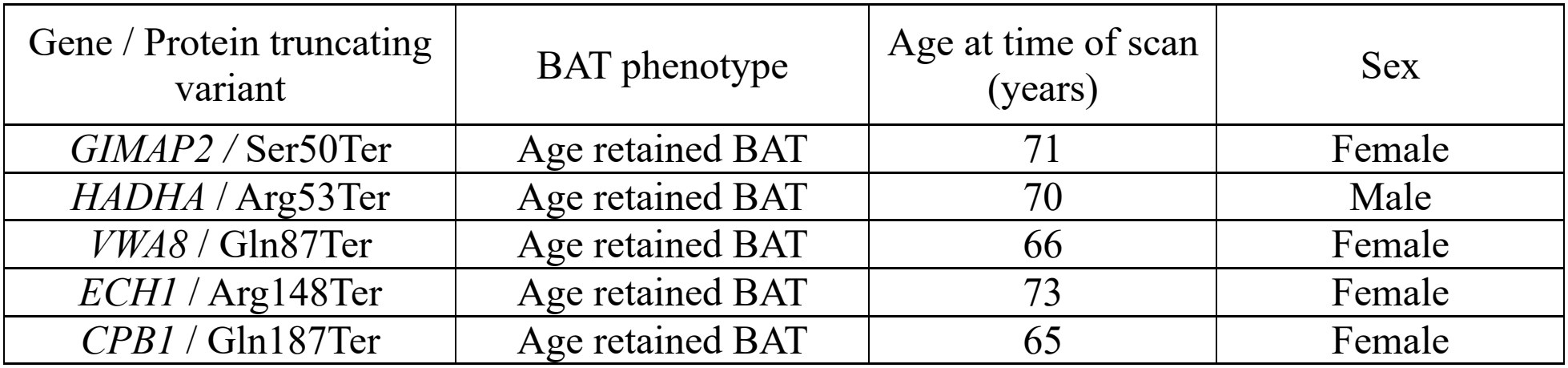
Protein-truncating variants identified in WES from patients with extreme BAT phenotypes in expanded BAT cohort.

| Gene / Protein truncating variant | BAT phenotype | Age at time of scan (years) | Sex |
|---|---|---|---|
| *GIMAP2 /* Ser50Ter | Age retained BAT | 71 | Female |
| *HADHA* / Arg53Ter | Age retained BAT | 70 | Male |
| *VWA8* / Gln87Ter | Age retained BAT | 66 | Female |
| *ECH1* / Arg148Ter | Age retained BAT | 73 | Female |
| *CPB1* / Gln187Ter | Age retained BAT | 65 | Female |

**Table S3.**
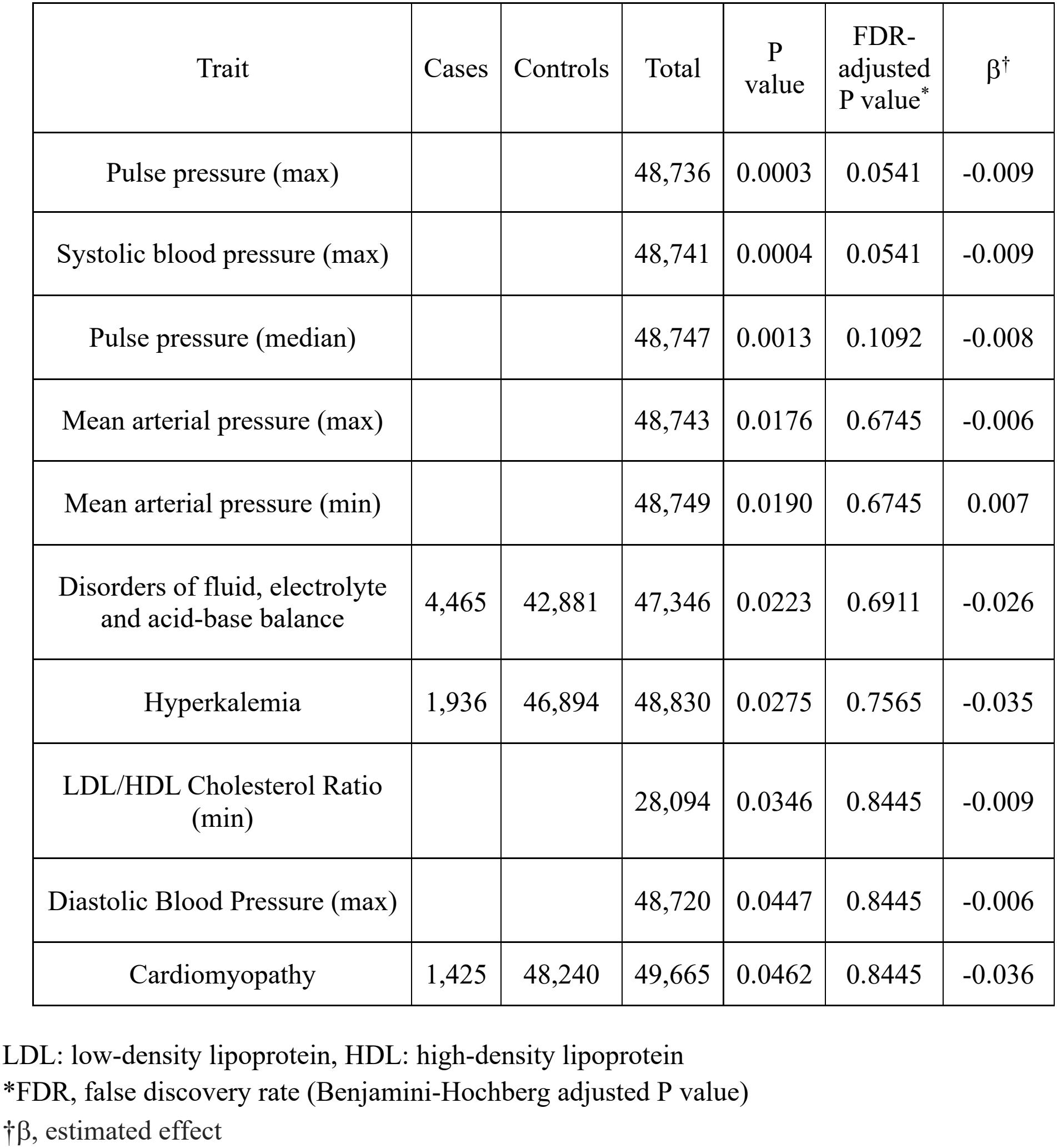
Cardiometabolic traits nominally associated with *VWA8* protein-truncating variants in the Mount Sinai Million cohort.

| Trait | Cases | Controls | Total | P value | FDR-adjusted P value<sup>*</sup> | β<sup>†</sup> |
|---|---|---|---|---|---|---|
| Pulse pressure (max) |  |  | 48,736 | 0.0003 | 0.0541 | -0.009 |
| Systolic blood pressure (max) |  |  | 48,741 | 0.0004 | 0.0541 | -0.009 |
| Pulse pressure (median) |  |  | 48,747 | 0.0013 | 0.1092 | -0.008 |
| Mean arterial pressure (max) |  |  | 48,743 | 0.0176 | 0.6745 | -0.006 |
| Mean arterial pressure (min) |  |  | 48,749 | 0.0190 | 0.6745 | 0.007 |
| Disorders of fluid, electrolyte and acid-base balance | 4,465 | 42,881 | 47,346 | 0.0223 | 0.6911 | -0.026 |
| Hyperkalemia | 1,936 | 46,894 | 48,830 | 0.0275 | 0.7565 | -0.035 |
| LDL/HDL Cholesterol Ratio (min) |  |  | 28,094 | 0.0346 | 0.8445 | -0.009 |
| Diastolic Blood Pressure (max) |  |  | 48,720 | 0.0447 | 0.8445 | -0.006 |
| Cardiomyopathy | 1,425 | 48,240 | 49,665 | 0.0462 | 0.8445 | -0.036 |

LDL: low-density lipoprotein, HDL: high-density lipoprotein
\*FDR, false discovery rate (Benjamini-Hochberg adjusted P value)
†β, estimated effect

**Table S4.**
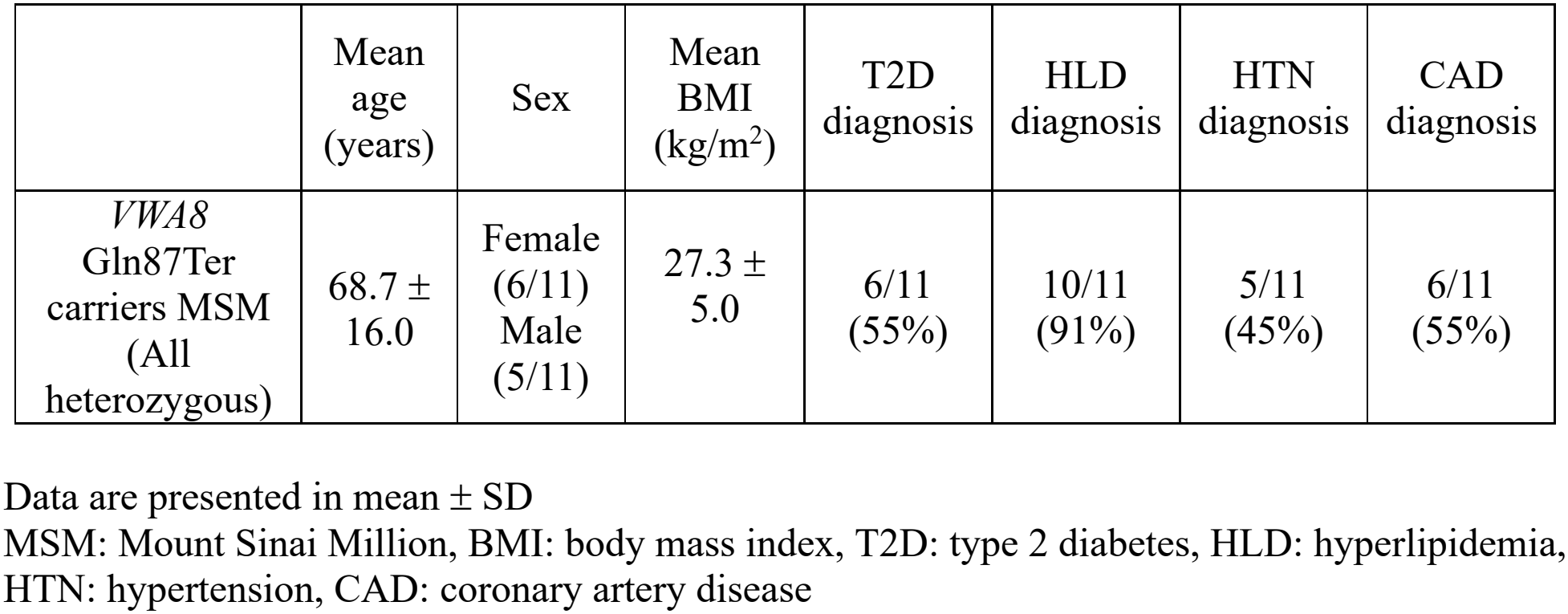
Clinical characteristics and disease prevalence among *VWA8* Gln87Ter carriers in the Mount Sinai Million Cohort.

**Table S5.** Clinical characteristics of the *VWA8* Gln87Ter index patient and additional Mass General Brigman Biobank carriers.

| *VWA8* Gln87Ter carriers (All heterozygous) | Age (years) | Sex | BMI (kg/m<sup>2</sup>) | T2D diagnosis | HLD diagnosis | HTN diagnosis | CAD diagnosis |
|---|---|---|---|---|---|---|---|
| Index patient MSK | 66 | F | 22.1 | No | No | No | No |
| Patient 1 MGBB | 61 | M | 26 | No | Yes | No | No |
| Patient 2 MGBB | 47 | F | 28 | No | No | No | No |

MSK: Memorial Sloan Kettering Cancer Center, MGBB: Mass General Brigman Biobank, F: female, M: male, BMI: body mass index, T2D: type 2 diabetes, HLD: hyperlipidemia, HTN: hypertension, CAD: coronary artery disease.

**Table S6.** Whole-exome sequencing quality metrics by exome capture kit in patients from Memorial Sloan Kettering Cancer Center.

| Category | Patients sequenced with<br>Agilent SureSelect | Patients sequenced with<br>IDT |
|---|---|---|
| Read Length (bp) | 115.04 | 104.03 |
| # of reads per sample (M) | 83.64 | 158.51 |
| Mean coverage at each targeted base | 98.45 | 182.53 |
| Median coverage at each targeted base | 95.14 | 183.07 |
| % of all reads that map to target | 53.69% | 58.67% |
| % of all bases that map to target | 35.71% | 43.44% |
| % of targeted bases read at least 10x | 92.92% | 98.40% |
| % of targeted bases read at least 20x | 89.56% | 97.89% |
| % of targeted bases read at least 30x | 85.38% | 96.87% |
| % of targeted bases read at least 40x | 80.45% | 94.76% |
| % Mean error rate | 0.33% | 0.35% |

Bp: base pairs, M: million reads

**Table S7.**
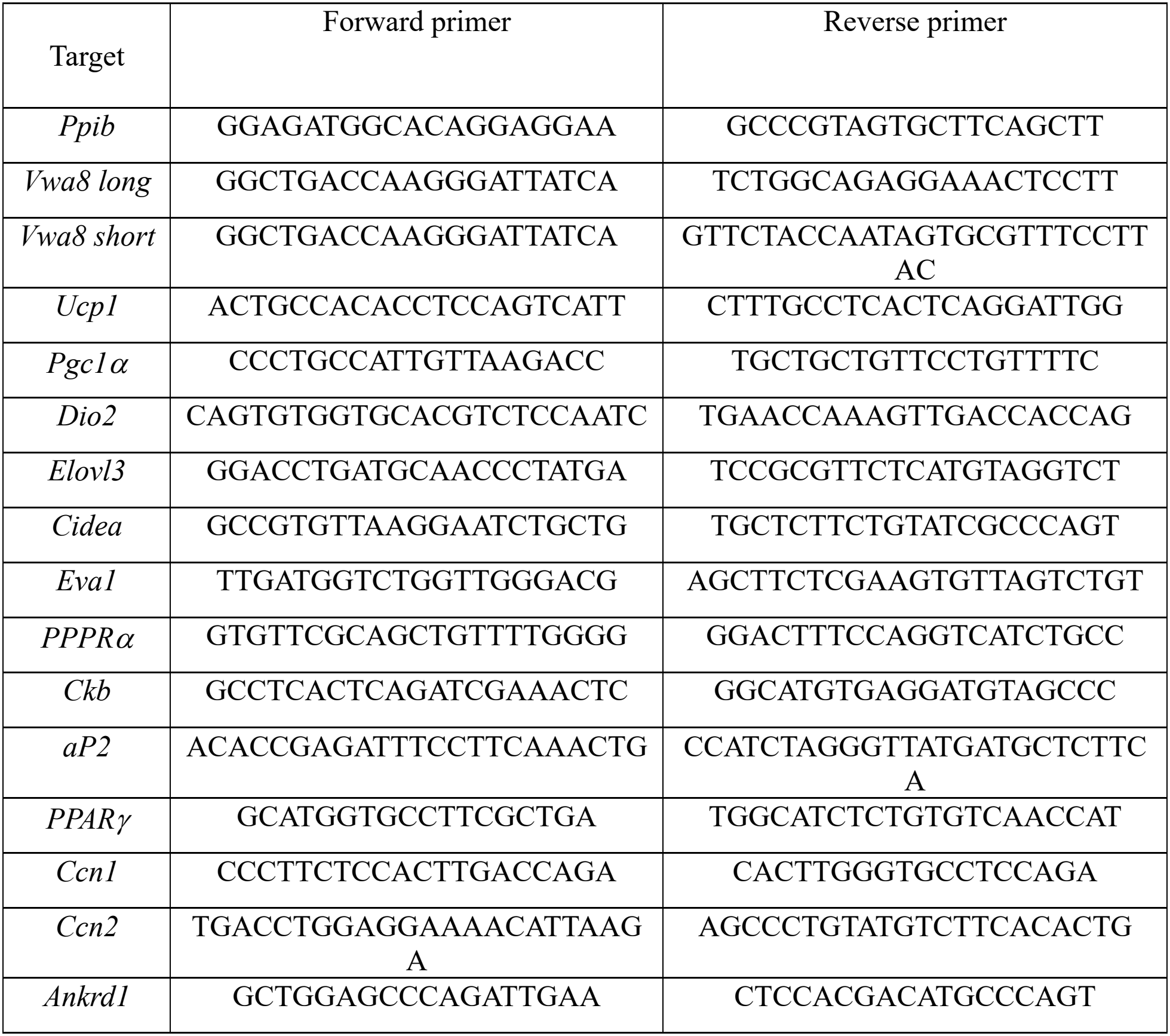
Primer sequences for quantitative PCR.

